# Biochemical and functional characterization of a small metal-binding protein from methane-oxidizing bacteria

**DOI:** 10.64898/2026.12.18.775348

**Authors:** Divyansh Prakash, José M. Ayala, Jessica M. Henard, Jordan D. Chang, Caitlin D. Palmer, Hemanthie W. Thantherige, Yunqiao J. Gan, Peter E. Doan, Brian M. Hoffman, Katherine W. Rush, Calvin A. Henard, Amy C. Rosenzweig

**Author notes:** To whom correspondence should be addressed: **Calvin A. Henard** - Departments of Biological Sciences and BioDiscovery Institute, University of North Texas, Denton, Texas, 76203, United States;, **Amy C. Rosenzweig** - Departments of Molecular Biosciences and Chemistry, Northwestern University, Evanston, Illinois 60208, United States.

## Abstract

Methane-oxidizing bacteria (MOB) convert methane to methanol using copper-dependent particulate methane monooxygenase (pMMO), a key metabolic enzyme that constitutes the majority of the membrane-bound protein. How MOB obtain copper for pMMO remains poorly understood. Here we report biochemical and functional characterization of a ∼10 kDa small metal-binding protein (SmbP1) isolated from *Methylococcus capsulatus* (Bath) as well as heterologous expression of SmbP homologs in *E. coli*. Bioinformatics analysis shows that SmbP genes are only present in MOB and ammonia-oxidizing bacteria (AOB). Of two SmbP gene copies in *M. capsulatus* (Bath), SmbP1 is a predicted four-helix bundle periplasmic protein that binds copper specifically in a type 2 site with *K*_d_ values of 15.4 µM for Cu(II) and 1.1 nM for Cu(I) and a midpoint potential of ∼51 mV vs SHE. Site-directed mutagenesis, combined with electron paramagnetic resonance (EPR) and X-ray absorption spectroscopies, indicates a N_2_O_1-2_ coordination sphere provided by two conserved histidines and a conserved glutamic acid residue. The *smbp1* gene is upregulated under conditions of nutrient stress, and its disruption enhances *M. capsulatus* (Bath) growth at high copper concentrations, which is correlated to the downregulation of several copper transport proteins. Overall, these data suggest an important role for SmbP proteins in MOB copper homeostasis.

## Introduction

Copper is central to the physiology of methanotrophic bacteria, which consume methane gas as a carbon and energy source and are a prime target for biomanufacturing and bioremediation applications (1, 2). In almost all methanotrophs, the initial metabolic reaction, the oxidation of methane to methanol, is catalyzed by particulate methane monooxygenase (pMMO), a highly abundant integral membrane protein found densely packed in intracytoplasmic membranes (ICMs) (3). Not only does pMMO have a copper active site (4), but ICM formation is also dependent on the presence of copper (5). In a regulatory mechanism referred to as the copper switch, some methanotrophs produce an iron-dependent, soluble MMO (sMMO) under copper-deplete conditions; once copper is available, sMMO expression is repressed and pMMO expression is mildly upregulated (6, 7). Under these conditions, pMMO comprises 20% of the total cellular protein (8) and 80% of the membrane-bound protein (9), underscoring the need for large amounts of copper. While pMMO can be depleted and reloaded with copper in vitro (4, 10), how it obtains essential copper in vivo remains unclear, with multiple copper delivery pathways operational in different methanotroph species. Similar questions surround copper delivery to the pMMO homolog ammonia monooxygenase (AMO), which requires copper to convert ammonia to hydroxylamine in nitrification (11).

Methanotrophs import copper through the outer membrane via several routes, including diffusion through porins, export and then re-uptake of the copper chelator methanobactin (12), and acquisition by an unknown mechanism modulated by the surface-associated and secreted copper-binding protein MopE (13). Once in the periplasm, multiple copper-binding proteins bind both Cu^+^ and Cu^2+^. Many of these proteins, including CopC (14), PmoF1, PmoF2 (15), and Csp family members (16), are not unique to methanotrophs, although CopC and PmoF1 are coregulated with pMMO in some strains (7). Copper import to the cytoplasm may be accomplished by CopD family members, which in methanotrophs adopt a unique architecture that includes a soluble cytochrome *c*-like domain implicated in Cu^2+^ reduction (17). Of particular interest are copper handling proteins that are unique to methane-oxidizing bacteria (MOB) and ammonia oxidizing bacteria (AOB), as such proteins could be promising targets for improving the efficiency of pMMOs and AMOs. For example, PmoD/AmoD proteins, which comprise a periplasmic copper binding domain and a single transmembrane helix, are present in multiple copies in the genomes, and are sometimes coregulated with the genes encoding pMMO (18). Disruption of the gene encoding PmoD in the *Methylosinus trichosporium* OB3b pMMO operon completely abrogates growth under copper-replete conditions (18), consistent with a function directly related to pMMO.

Another protein unique to MOB and AOB is the small metal-binding protein (SmbP, ∼10 kDa). SmbP was first isolated from the ammonia oxidizer *Nitrosomonas europaea* more than two decades ago (19) and has been largely ignored since, other than being used as a tool to enhance recombinant protein expression (20-22). In *N. europaea*, the amount of SmbP in the periplasm correlated with increased copper in the growth medium (19). The biochemistry and function of SmbP in methane-MOB has not been investigated. The genome of the widely studied methanotroph *Methylococcus capsulatus* (Bath) contains two copies of the *smbP* gene, MCA1082 and MCA2111, encoding SmbP1 and SmbP2, respectively. Here we show that SmbP1, both recombinant and isolated directly from *M. capsulatus* (Bath), binds a single copper ion with a N_2_O_1-2_ coordination environment in a type 2 site, defined by site-directed mutagenesis, electron paramagnetic resonance (EPR), and X-ray absorption spectroscopic analyses. Further, in vivo studies of SmbP1 regulation support a link between SmbP1 and *M. capsulatus* (Bath) copper homeostasis. Taken together, these findings suggest that SmbP proteins play an important role in the physiology of MOB and AOB.

## Results and Discussion

### Bioinformatics analysis of SmbP proteins

A detailed bioinformatics analysis shows that SmbP is present only in MOB and AOB (Fig. 1*A*) and often in multiple copies. For example, *M. capsulatus* (Bath), *Methylosinus trichosporium* OB3b, and *Methylotuvimicrobium buryatense* 5GB1C all have two copies, while *Methylocystis parvus* OBBP has four copies and *N. europaea* has two copies. Genome neighborhood analysis shows that most genes encoding SmbP are not within operons (∼70%), with the remainder in varied genomic contexts (Fig. S1). The average length of SmbP sequences is 100-130 amino acids (Fig. S2), and most sequences have a signal peptide for secretion into the periplasm (Fig. S3).

**Figure 1.**
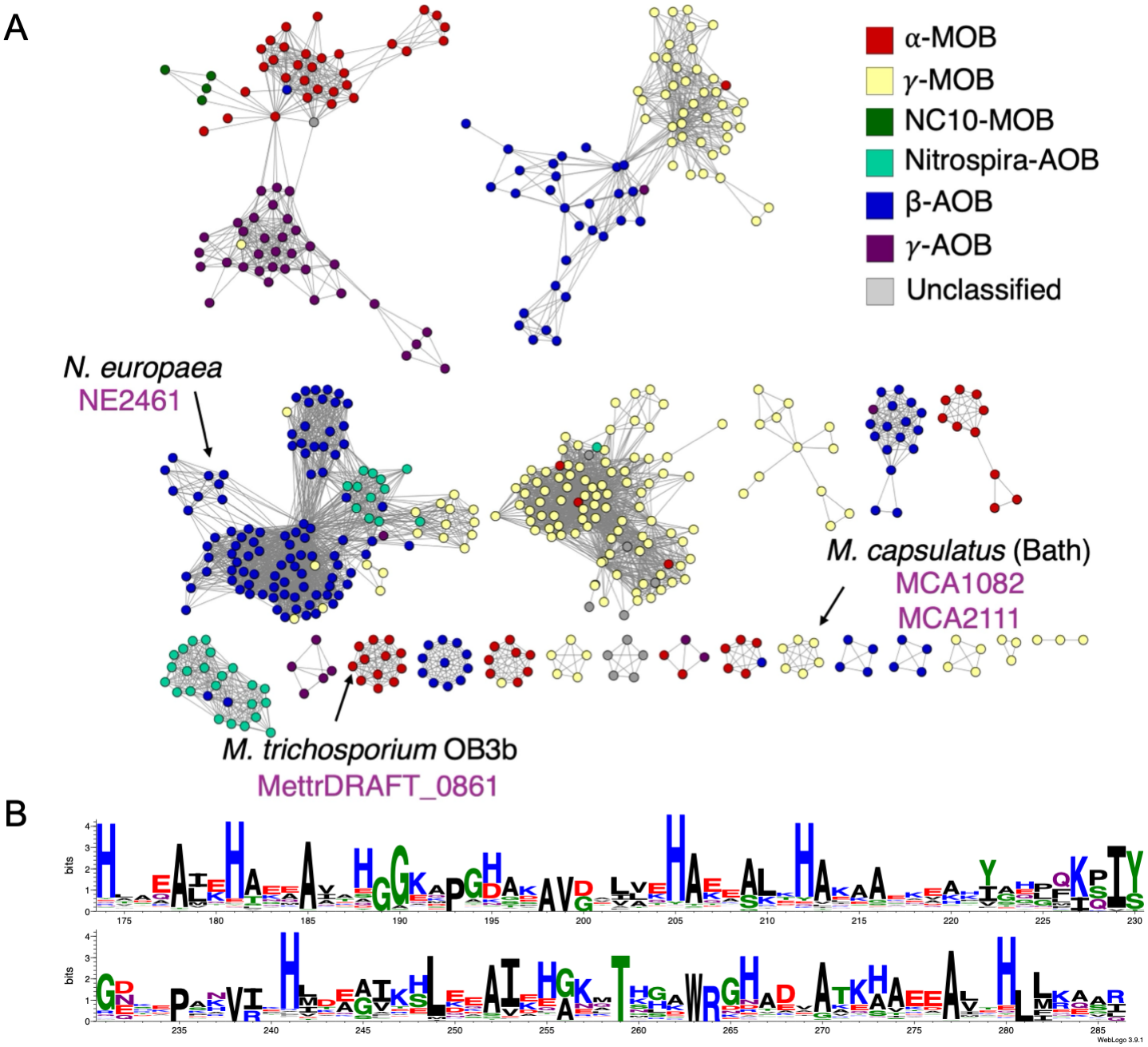
Bioinformatics of the SmbP family. (*A*) Sequence similarity network (SSN) for SmbP homologs generated using the EFI-EST network generation tool with 599 repnode sequences (830 total sequences), E-value: 25 at 65% identity; the color coding indicates SmbP homologs found in different types of MOB and AOB. (*B*) Sequence alignment of SmbP homologs generated using WebLogo.

SmbP sequences (Table S1) are predicted by AlphaFold3 (23) to adopt a four-helix bundle structure. An alignment of 830 SmbP sequences reveals a number of highly conserved histidines that occur in roughly a 7,7,5 amino acid repeat pattern starting with histidine (Fig. 1*B*). In this repeat pattern, the 7-amino-acid repeats are standard amphipathic motifs having both hydrophobic (Leu, Ala) and hydrophilic residues (Glu, Lys) that maintain alpha-helical character. The histidine residues in these repeats are potential metal-binding residues, along with glutamic or aspartic acid, as suggested previously for *N. europaea* SmbP (19) Almost all the SmbP sequences lack cysteine, methionine, tryptophan, and tyrosine residues. Interestingly, *M. capsulatus* (Bath) SmbP1 contains 8 histidine residues whereas *M. capsulatus* (Bath) SmbP2 contains a single histidine residue (Table S1), suggesting that the former is more likely a metal binding protein.

### SmbP proteins bind copper

SmbP is abundant in the soluble fraction of *M. capsulatus* (Bath) cell extracts, but is difficult to isolate because it coelutes from anion exchange and size exclusion columns with other ∼10-12 kDa proteins. To facilitate purification, we generated plasmids for inducible, ectopic expression of C-terminal 3xFLAG-tagged SmbP1 (MCA1082) or SmbP2 (MCA2111). *M. capsulatus* (Bath) cells expressing the 3xFLAG SmbP proteins were grown in the presence of 25 µM CuSO_4_ under a 3:1 mixture of air: methane in a fermenter, and the protein was purified using an anti-FLAG M2 agarose affinity column (24). Successful purification of tagged SmbP1 protein was confirmed by Western blot analysis using an anti-FLAG M2 FITC mouse monoclonal antibody (Fig. S4) and by proteomics analysis. The 3xFLAG SmbP1 protein isolated directly from *M. capsulatus* (Bath) did not contain any appreciable metal, but addition of three equivalents Cu(II) followed by incubation for 2 h with gentle stirring at 4 °C and desalting using a PD-10 column to remove unbound metal resulted in binding of one equivalent (Fig. 2*A*,). The purified 3xFLAG SmbP2, which contains only a single histidine residue, did not bind copper (Fig. 2*A*) and was therefore not characterized further.

**Figure 2.**
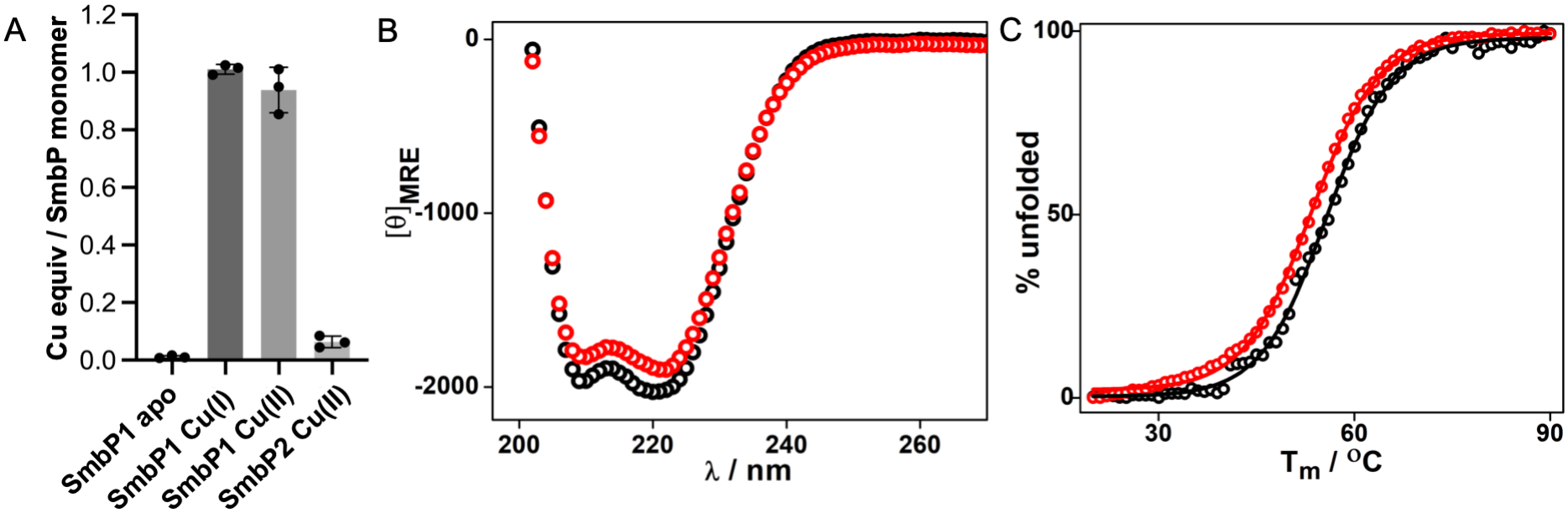
Copper binding and secondary structure of *M. capsulatus* (Bath) SmbP. (*A*) ICP-MS analysis of apo and copper-loaded 3xFLAG SmbPs. (*B*) Circular dichroism (CD) signal for apo (black) and Cu(II)-bound SmbP1 (red) recorded in 5 mM MES, pH 6.8, at room temperature. (*C*) Thermal melting profiles of apo (black) and Cu(II)-bound SmbP1 (red) monitored at 222 nm.

For detailed investigation, SmbP1 was expressed heterologously in *E. coli* with a Strep tag and purified to homogeneity (Fig. S5). The CD spectrum of heterologously-expressed SmbP1, which is isolated without bound metal (apo) shows features at 208 nm and 222 nm, confirming the predicted alpha-helical fold (Fig. 2*B*). Apo-SmbP1 is thermostable and undergoes a transition from a folded to unfolded state with a *T*_m_ of ∼58-60 °C (Fig. 2*C*). The oligomerization state of apo-SmbP1 was confirmed by size exclusion chromatography with multi-angle light scattering (SEC-MALS) to be a monomer at 3 mg/mL protein concentration (Fig. S6*A*).

To assess the metal binding specificity of SmbP1, divalent metal ions (3 equivalents of Fe, Ni, Co, Cu, Zn) were separately added to apo-SmbP1 and incubated for 2 h with gentle stirring at 4 °C. After 2 h, the samples were desalted using a PD-10 column to remove any unbound metal. According to inductively coupled plasma mass spectrometry (ICP-MS) measurements, heterologously-expressed SmbP1 selectively binds one Cu(II) ion (Fig. S7), similar to 3xFLAG SmbP1 from *M. capsulatus* (Bath) (Fig. S8). The Cu(II)-loaded SmbP1 samples show a d-d absorption feature at 615 nm (185 M^-1^cm^-1^) at pH 6.8, characteristic of a type 2 Cu binding site (25) (Fig. 3*A*, Table 1). To check if SmbP1 also binds Cu(I) ions, the apo protein was incubated with 3 equivalents Cu(I)-tetrakis acetonitrile solution in an anaerobic chamber for 2 h, followed by desalting and ICP-MS analysis, which revealed binding of one Cu(I) ion (Fig. 2*A*). As expected, the electronic transition centered at 615 nm was absent in Cu(I)-SmbP1 (Fig. 3*A*).

**Figure 3.**
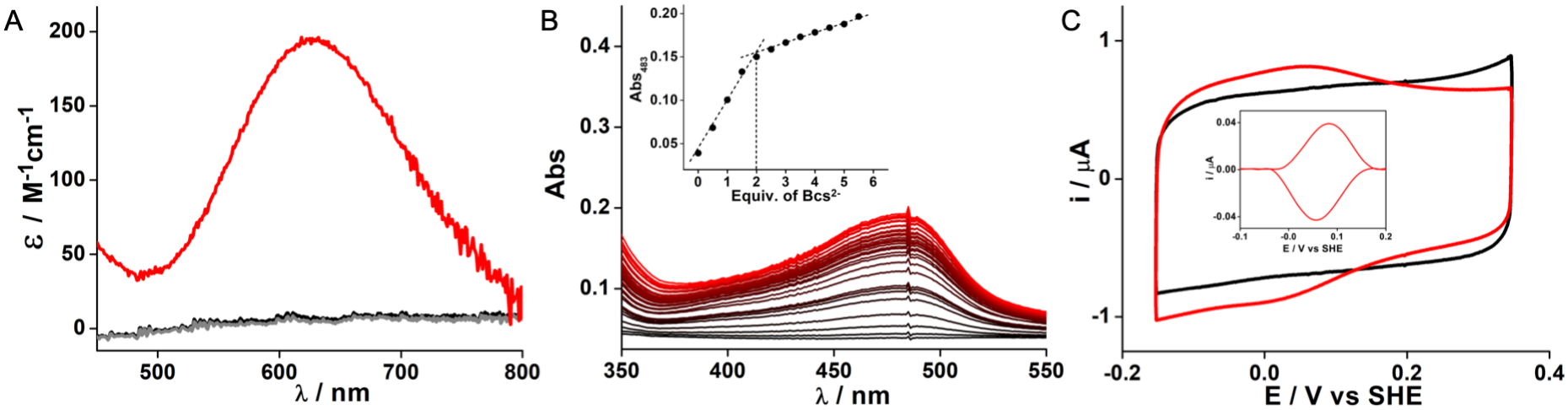
Copper-binding properties of 3xFLAG-SmbP1 from *M. capsulatus* (Bath). (*A*) Electronic absorption spectra of 1 mM protein in 50 mM MES, pH 6.8 showing a d-d absorption band for Cu(II)-SmbP1 (red) at 615 nm; no bands observed for Cu(I)-SmbP1 (gray) and apo-SmbP1 (black). (*B*) UV-Vis spectra showing the formation of [Cu(Bcs)_2_]^3-^ at 483 nm during gradual addition of Bcs^2-^ to Cu(I)-SmbP1 in 50 mM MES, pH 6.8. A plot of A_483_ versus equivalents of Bcs^2-^ saturates at 2 equivalents (inset). (*C*) Cyclic voltammogram of Cu-SmbP1 (red) showing the reduction and oxidation peaks on a PGE electrode in 80 mM mixed buffer at pH 6.8. The blank electrode (black) did not show any peaks in the observed signal range. The inset shows the background-subtracted peak for Cu-SmbP1.

**Table 1.** UV-Vis and EPR analysis of SmbP proteins and variants.

| Sample | Residues mutated to alanine | Retained Cu binding Site | λ<sub>d-d</sub> (nm)<br>(ε (M<sup>-1</sup>cm<sup>-1</sup>) | *g*<sub>z</sub> | *A*<sub>y</sub> (MHz) |
|---|---|---|---|---|---|
| *M. capsulatus* (Bath) |  |  |  |  |  |
| 3x FLAG SmbP1 (MCA1082) | N/A | all | 615 (185) | 2.32 | 450 |
| WT Cu-SmbP1 | N/A | all | 615(178) | 2.32 | 450 |
| variant 1 | H32, H62, E35, H39,H55, H74, H88, H93, H107 | none | n.o. | N/A |  |
| variant 2 | H74, H88, H93, H107 | 1, 2, 3 | 615 (156) | n.d. |  |
| variant 3 | H32, H62, E35, H39, H55 | 4, 5 | 550 (176) | n.d. |  |
| variant 4 | H32, H55, H74, H88, H93, H107 | 2 | n.o. | n.d. |  |
| variant 5 | H39, H55, H74, H88, H93, H107 | 1 | 615 (156) | 2.32 | 450 |
| SmbP2 (MCA2111) | N/A | N/A | n.o. |  |  |
| *N. europaea* SmbP (NE2461) |  | all | 635 (215) | 2.31 | 452 |
| *M. trichosporium* OB3b SmbP (MettrDRAFT_0861) |  | all | 620 (n.d.) | n.d. |  |

N/A is not applicable; n.o. is not observed; n.d. is not determined

Next, the binding affinity of SmbP1 for Cu(I) was determined using a competitive titration assay with the Bcs^2-^ ligand (26). Titration of Cu(I)-SmbP with Bcs^2-^ resulted in the formation of a [Cu(Bcs)_2_]^3-^ complex with an absorption feature at 483 nm (Fig. 3*B*), which saturated at ∼2 equivalents Bcs^2-^ (Fig. 3*B*, inset). The binding affinity for Cu(I) was determined to have a *K*_d_ value of 1.1 nM. Finally, the redox potential of SmbP1 was measured using protein film voltammetry. Cyclic voltammograms of Cu-SmbP1 showed reduction and oxidation peaks at 37 mV and 65 mV, respectively, yielding a midpoint potential of ∼51 mV vs SHE (Fig. 3*C*). Using the redox potential of SmbP1, the *K*_d_ for Cu(II) was determined using the Nernst equation to be 15.4 µM. Thus, SmbP1 binds to Cu(I) more strongly than Cu(II). The CD spectrum (Fig. 2*B*) and the thermal melting profile (Fig. 2*C*) of Cu(II)-bound SmbP1 are similar to those of apo-SmbP1, suggesting that copper binding does not change the protein folding or stability. SEC-MALS analysis of Cu(II)-bound 3xFLAG SmbP1 showed no aggregation and indicated the presence of only monomer (molecular weight of 10.5 kDa ± 0.1% and polydispersity index of 1.0 ± 0.049%) (Fig. S6*B*). Further, SEC-MALS analysis of heterologously expressed Cu(II)-SmbP1 also indicated the presence of only monomers (Fig. S6*C*).

To determine if other SmbPs also bind copper, the previously reported SmbP homolog (NE2461) from *N. europaea* (19) was also expressed in *E. coli*. SEC analysis of samples at 3 mg/mL and 14 mg/mL revealed a monomer and a mixture of monomers and dimers, respectively (Fig. S9). Copper loading followed by ICP-MS revealed that this SmbP binds 2.17 ± 0.09 equivalents of Cu per monomer, whereas it was previously reported to bind up to 6 equivalents (19). The *N. europaea* SmbP also exhibits an electronic absorption band at 635 nm (215 M^-1^cm^-1^) (Fig. S10, Table 1), slightly red-shifted when compared to *M. capsulatus (Bath)* SmbP1. An additional SmbP homolog from *M. trichosporium* OB3b (MettrDRAFT_0861) was also expressed in *E. coli*. This sample showed oligomerization at 3 mg/mL (Fig. S9), and aggregated at higher concentrations, precluding further analysis.

### M. capsulatus (Bath) SmbP1 binds copper via 2 His and 1 Glu

To identify the copper-binding residues in *M. capsulatus* (Bath) SmbP1, a series of site-specific variants were generated using the *E. coli* expression system (Table 1) and investigated systematically. Using the Alphafold3 model as a guide, five potential copper-binding sites were identified (Fig. 4*A*). Residues His32, His62, and Glu35 form site 1, and residues His62, Glu35, and His39 form site 2; both sites are tricoordinated by 2N and 1O atoms. Sites 3, 4, and 5 each involve two histidine residues. First, all the potential metal binding residues (variant 1) were mutated to alanine. The disappearance of the d-d band at 615 nm suggests that at least one of the five sites is involved in Cu(II) binding. Variant 2, in which the putative ligands for sites 4 and 5 were replaced with alanine, exhibited the 615 nm d-d absorption band, suggesting Cu(II) binding occurs at one of the sites 1, 2, or 3 (Fig. 4*B*, Table 1).

**Figure 4.**
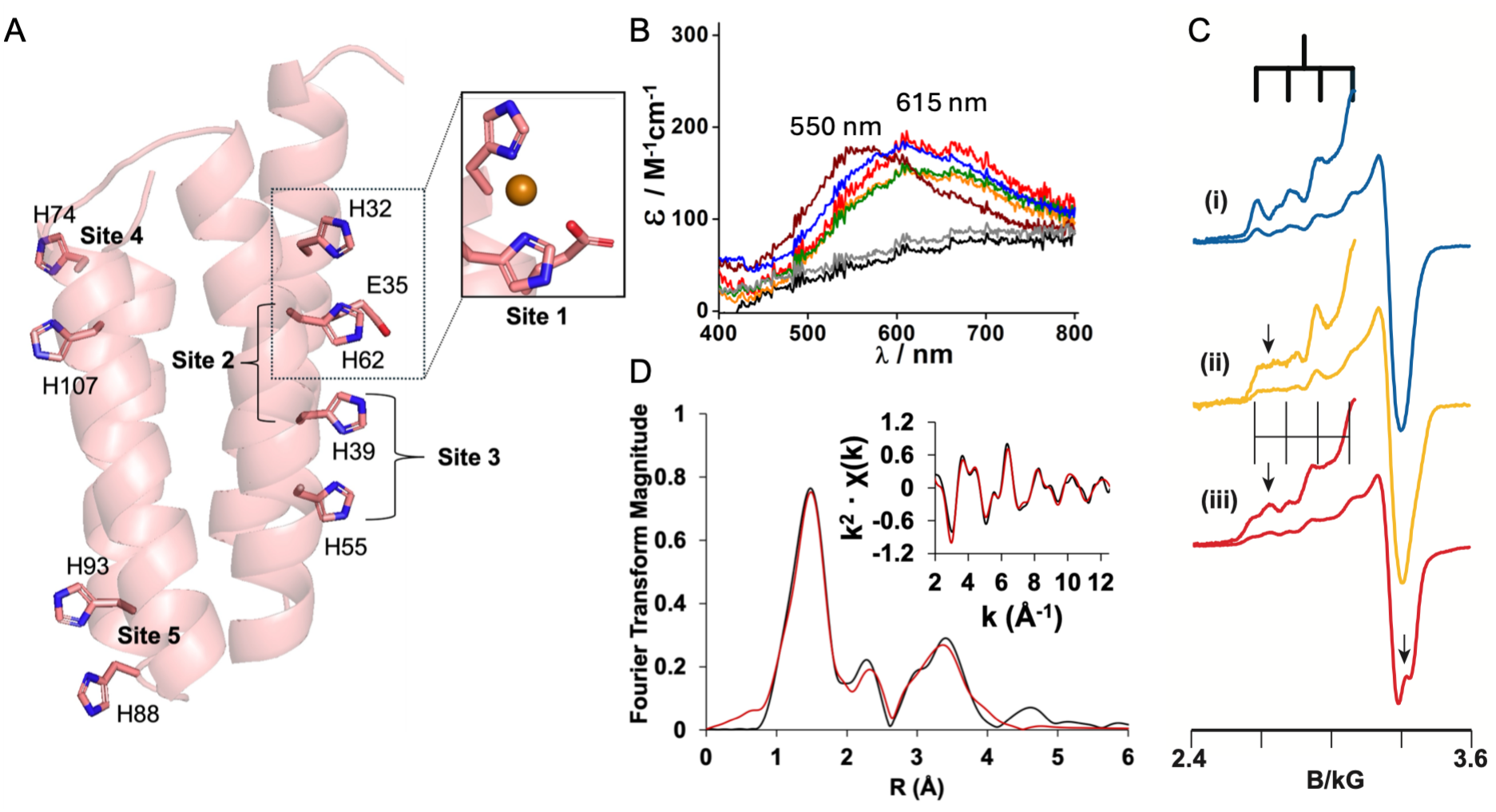
Identification of the *M. capsulatus* (Bath) SmbP1 copper-binding site. (*A*) AlphaFold3 model of SmbP1 showing the potential copper-binding sites 1-5. The inset shows site 1 modeled with a copper ion coordinated by ligands His32, His62, and Glu35. (*B*) An overlay of d-d absorption bands observed for the WT and SmbP1 variants in 50 mM MES buffer, pH 6.8: WT (blue), variant 1 (black), variant 2 (green), variant 3 (wine), variant 4 (gray), variant 5 (orange), and 3xFLAG native SmbP1 (red). (*C*) EPR spectra of Cu(II)-bound WT (blue), variant 5 (orange), and 3xFLAG native (red) SmbP1 samples. (*D*) EXAFS analysis of WT Cu-SmbP1 showing the Fourier transform and the simulated fits for the 2N model in R space and in *k* space (inset).

A variant was then created in which all the residues comprising sites 1, 2, and 3 were replaced with alanine (variant 3). This variant exhibited a shift in the d-d band to ∼550 nm (Fig. 4*B*, brown trace), suggesting a different mode of copper binding in the absence of residues contributing to sites 1, 2, and 3. Replacement of the residues at sites 1, 3, 4, and 5 with alanine (variant 4) resulted in disappearance of the d-d band, confirming that site 2 is not the metal-binding site (Fig. 4*B*, gray trace). The overall alpha-helical behavior was retained in all the variants, as shown by retention of the CD signals at 208 nm and 222 nm. (Fig. S11). Finally, we removed His39 and His55 in addition to the sites 4 and 5 residues (variant 5), retaining only site 1. Reappearance of the d-d band at 615 nm in variant 5 confirmed site 1 to be the copper-binding site. This interpretation is consistent with the bands at 615 nm observed for wild-type (WT) heterologously-expressed SmbP1 as well as the native 3xFLAG SmbP1 isolated from *M. capsulatus* (Bath) (Fig. 4*B*, Table 1).

EPR spectra were also recorded for the singly Cu-bound (i) heterologously -expressed WT Cu-SmbP1, (ii) variant 5, and (iii) 3xFLAG Cu-SmbP1. All spectra show a mixture of different type 2 Cu(II) EPR species (Fig. 4*C*). One species in common between the three spectra dominates the WT spectrum and is characterized by g_||_ = 2.32 and A_||_ = 450 MHz (Table 1) with the four ^63^Cu (I = 3/2) A_||_ hyperfine features shown by the vertical marks above the WT spectrum and repeated below (Fig. 4*C*). Arrows above the g_||_ region of the other two spectra indicate A_||_ features of a second species, with an additional feature in the g_⊥_ region of 3xFLAG Cu-SmbP1. The spin-Hamiltonian parameters of the species that dominates the WT spectrum are consistent with a Cu(II) complex with mixed N_2_O_2_ coordination (27). The numerical derivative of the WT EPR spectrum further shows a set of 14 G splittings near g = 2.056 that are consistent with coordination by two histidine imidazoles (Fig. S12). The other species in the spectra appears to have smaller g_||_ and larger A_||_, which would suggest a more N-rich coordination environment, but these contributions are not easily assigned. The EPR spectrum of *N. europaea* SmbP is also suggestive of a type 2 Cu center with N_2_O_1-2_ coordination based on the parameters obtained, g_||_ = 2.31; A _||_ = 452 MHz (Fig. S13), and a comparison to the Blumberg-Peisach plot for other copper proteins (27).

Based on the His_2_Glu ligand set identified from mutagenesis and the predicted Cu(II) coordination from EPR, extended X-ray absorption fine structure (EXAFS) data collected at the Cu K-edge were simulated by atomic models including two His ligands and a variable number of additional N/O ligands. EXAFS simulations cannot confidently discriminate between *z* ± 1 scattering atoms, such as N and O, but ligand identity can be implied by bond lengths and ligand features. A simulation including two His ligands fits well to the experimental data with Cu-N distances of 1.97 Å, typical of Cu-His coordination in metalloproteins (Fig. 4*D*, Table 2) (28-30). Inclusion of single and multiple scattering paths to the γ and *δ* C and N atoms of the histidine imidazole ring improved goodness-of-fit statistics, reinforcing the conclusion that the copper in Cu(II)-SmbP1 is coordinated by histidine.

**Table 2.** EXAFS fitting parameters for a His_2_ model for EXAFS of the WT Cu(II)-SmbP.

| Path | *N* | R (Å) | σ<sup>2</sup> (Å<sup>2</sup>) | ΔE<sub>0</sub> (eV) | R-factor (x10<sup>3</sup>) |
|---|---|---|---|---|---|
| Cu-Nε (single scattering) | 2 | 1.97 | 0.001 | 5.7 | 28.1 |
| Cu…Cδ (single scattering) | 4 | 2.90 | 0.009 |  |  |
| Cu…Nε…Cδ (multiple scattering) | 8 | 3.11 | 0.016 |  |  |
| Cu…Cγ/Nγ (single scattering) | 4 | 3.92 | 0.007 |  |  |
| Cu…Nε…Cγ/Nγ (multiple scattering) | 8 | 2.33 | 0.010 |  |  |

Additional N or O ligands in the simulations modestly improved overall goodness-of-fit statistics (Table S2, Fig. S14). The highest ranked fit includes two Cu-N/O paths at distances of 2.08 Å and 2.42 Å. The shorter interaction has a high Debye-Waller (DW) factor that is not reasonable for a ligand in the primary coordination sphere, indicating a rejection of that interaction from the simulation, a high level of disorder, and/or partial occupancy of that interaction. The next-best ranked model includes only the longer path (2.46 Å), but the fitting routine yields a high DW factor for one of the multiple scattering paths. Some metrical disorder could arise from treating the His ligands as degenerate in the simulations; these shells were not parameterized individually to avoid overfitting the data. Overall, the EXAFS data indicate that SmbP1 coordinates Cu(II) with two His ligands, and potentially additional N/O ligands from the protein binding site, consistent with the predicted N_2_O_1-2_ ligands from mutagenesis and EPR. Distances for Cu(II) coordination to water (2.4-2.5 Å) (31-33) and monodentate interactions with Asp or Glu (2.3-2.7 Å) (34-36) are observed in structures of other copper metalloproteins with two His ligands in their coordination spheres.

### Physiological role of M. capsulatus (Bath) SmbP1

To probe the role of SmbP1 in *M. capsulatus* (Bath) physiology, we performed RT-qPCR of *smbp1* and *smbp2* under conditions of methane starvation. While *smbp1* is highly upregulated under these conditions, *smbp2* is down regulated (Fig. 5*A*). This observation is consistent with SmbP1 playing an important role in growth, perhaps related to copper acquisition for pMMO. To determine whether SmbP1 is linked to copper homeostasis in *M. capsulatus* (Bath), we next evaluated *smbP1* transcription under copper-replete and -deplete cultivation conditions. In contrast to the genes encoding subunits of sMMO (*mmoX*) and pMMO (*pmoC*), which are known to be copper-regulated (6, 7), RT-qPCR analysis showed that *smbP1* expression is comparable in cells cultivated in medium containing 0, 5, or 25 µM copper (Fig. 5*B*). Similarly, evaluation of an *M. capsulatus* (Bath) strain harboring a promoter-probe plasmid with the P_*smbP1*_ promoter driving superfolder GFP transcription showed no change in *smbP1* expression at different copper concentrations (Fig. S15). Notably, transcriptomic data show that expression of *smbP* from *M. trichosporium* OB3b is upregulated by copper (37).

**Figure 5.**
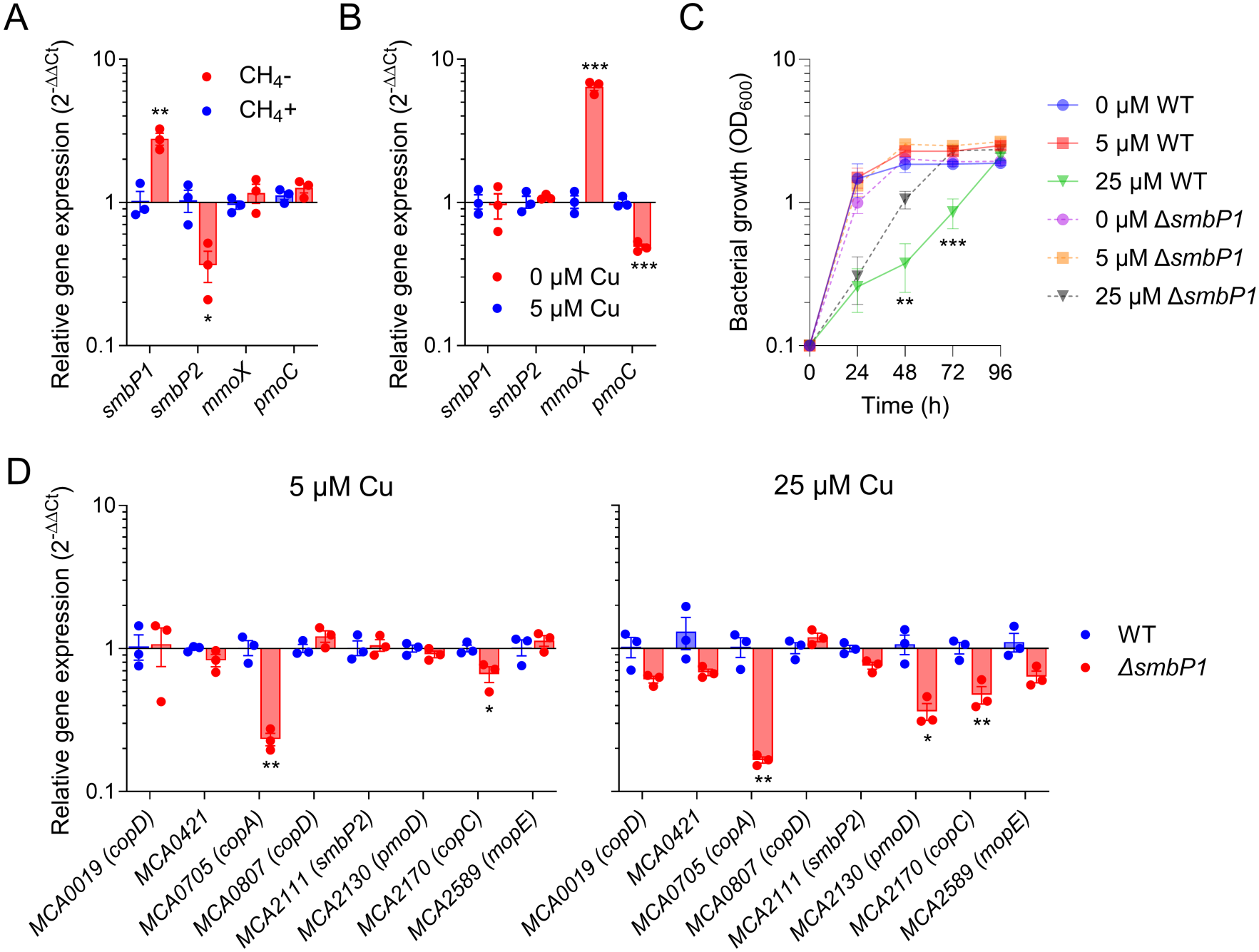
SmbP1 is linked to *M. capsulatus* copper homeostasis. RT-qPCR showing the gene expression of MMOs and SmbP1 in response to (*A*) methane starvation or (*B*) copper depletion. (*C*)Growth curves of WT and Δs*mbP1 M. capsulatus* (Bath) in NMS with 0, 5, or 25 µM Cu. (*D*)RT-qPCR analysis of copper-associated genes in WT and Δs*mbP1* strains cultivated with 5 or 25 µM Cu. * *p* ≤ 0.05, ** *p* ≤ 0.01, *** *p* ≤ 0.001.

We next generated a Δ*smbp1* knock-out strain and measured its growth with varying Cu availability. The Δ*smbp1-*deficient strain grew similarly to the isogenic wild-type control in medium with 0 or 5 µM Cu (Fig. 5*C*). In contrast, Δ*smbp1* was more resistant to 25 µM Cu, which significantly inhibited WT growth under these cultivation conditions. To test whether this resistance is due to decreased copper accumulation, we measured the intracellular copper content for Δ*smbp1* and WT *M. capsulatus* (Bath) grown at different copper concentrations. Surprisingly, the Δ*smbp1* cells contained more copper than the WT cells at 25 µM Cu (Fig. S16). To further probe the basis for this phenotype, RT-qPCR was performed to assess the effect of removing SmbP1 on the expression of copper-associated genes including *copA* (MCA0705), *copC* (MCA2170), *copD* (MCA0019 and MCA0807), *pmoD* (MCA2130), *mopE* (MCA2589), and a cytochrome *c*_553o_ family protein (MCA0421), at both 5 and 25 µM Cu (Fig. 5*D*). Interestingly, *copA* genes, which function in copper detoxification by pumping excess Cu(I) ions out of the cytoplasm to the periplasm (38), are significantly downregulated in the Δ*smbp1* mutant at both 5 µM and 25 µM copper, which could explain the increased copper content of the Δ*smbp1* cells. Other statistically significantly downregulated (more than 2-fold) genes in the Δ*smbp1* mutant include *pmoD* and *copC*. The increased growth exhibited by the *smbP1*-deficient strain at high copper concentrations may also be due to increased intracellular copper, which could enhance pMMO activity. Unraveling the precise function of SmbP1 and its copper binding site will require extensive additional characterization of the Δ*smbp1* mutant.

### Experimental procedures

#### Identification and network analysis of SmbP homologs

All protein sequences matching the SmbP PFAM profile hidden Markov model (HMM) (PF16785) and associated metadata were obtained from the JGI-IMG database (https://img.jgi.doe.gov/, January 23^rd^, 2025), comprising 830 total sequences (Supplementary File S1). Initial SSNs were generated using the Enzyme Function Initiative-Enzyme Similarity Tool (EFI-EST). An E-value cut off of 1E-25 was used, and sequences with 65% identity were clustered into single nodes, decreasing overrepresented sequences and yielding a final network with 599 representative nodes with unique sequences (Supplementary Files S2, S3). The EFI-EST representative nodes were then correlated with the input list of proteins, and the amino acid sequences for only the representative nodes were retrieved. A tab-delimited text file identifying characteristics of interest for each node was overlaid onto the network using Cytoscape-3.5.1. The phylum and sequence length were obtained and exported via JGI. A sequence logo was generated using WebLogo, and conservation information was added to the SSN metadata and visualized.

#### Genome clustering of SmbP neighborhoods

Metadata for all genes within five ORFs of SmbP (i.e., ±5 genes upstream and downstream) that occur in >2.0% of the SmbP neighborhoods were collected. Neighboring genes were classified by annotated PFAM and TIGRFAM profile HMMs. These traits and the SmbPs associated with them were subjected to hierarchical clustering as described previously, using the R package “prettyClusters” (39). Briefly, clustering was calculated in R using the Manhattan method (absolute distance) in the dist function to calculate the distance matrix. Clustering was determined using the Ward.D2 method in the hclust function. To generate dendrograms and a heatmap from the hierarchical clustering data, the heatmap.2 functions in gplots were used. Clustered sets of traits were determined using a cluster cutoff to establish 11 primary operon groups. Neighborhood architectures were visually inspected to identify protein functions, and any genes likely to be unrelated to copper homeostasis were eliminated. Finally, 3-5 randomly selected SmbPs from each of the largest 11 operon families were checked to visually confirm the clustering results.

#### Bacterial strains and cultivation

Bacterial strains and plasmids used in this study are listed in Table S3. *Escherichia coli* DH10B and S17-1 strains were cultured in lysogeny broth (Lennox) with kanamycin (50 µg/mL) or gentamicin (10 µg/mL), as necessary, for maintenance of plasmids and for transformant selection. *M. capsulatus* (Bath) cultures were maintained on nitrate mineral salts (NMS) solid medium in a stainless-steel gas chamber (Schuett-Biotech GmbH, Germany) supplied with 20% CH_4_ (v/v in the gas phase and incubated at 37 °C as previously described (40). All plasmid constructs were transferred to *M. capsulatus* (Bath) via biparental conjugation as previously described (41). Methanotroph transconjugants were selected on NMS solid medium containing 25 µg/mL kanamycin or 15 µg/mL gentamicin, and selected antibiotic-resistant colonies obtained following conjugation were verified to have the expected genotype via PCR followed by Sanger sequencing. *M. capsulatus* (Bath) strains were also cultivated in liquid NMS in 150 mL acid-washed serum vials sealed with butyl rubber stoppers and supplied with 20% CH_4_ added to the headspace via syringe. To compare the effect of copper on growth, promoter activity, or gene expression, strains were cultured overnight in liquid NMS with 5 µM Cu, pelleted, and washed and resuspended in Cu-deplete NMS. Washed cells were diluted to OD_600_ = 0.01 in 10 mL NMS containing 0 µM, 5 µM, or 25 µM Cu and cultured with orbital shaking at 37 °C. For CH_4_ starvation experiments, *M. capsulatus* (Bath) was cultivated in liquid NMS in serum vials with 20% CH_4_ in air to OD_600_ = 0.5. Then, the vial headspace was exchanged with air only and incubated for 4 h before gene expression analysis.

#### Construction of the smbP knockout, 3XFlag SmbP1, and promoter-reporter strains

Primers used for plasmid/strain construction are shown in Table S4. PCR amplicons used in plasmid construction were generated using Q5 Hi Fidelity DNA Polymerase and were purified using a Monarch PCR&DNA clean-up kit (New England Biolabs). DNA fragments were assembled using NEBuilder HiFi DNA Assembly Master Mix (New England Biolabs). The smbP (MCA1082) knockout plasmid for marker-exchange mutagenesis was constructed by isothermal assembly of 1) 1 kbp upstream and 2) 1 kbp downstream regions flanking the MCA1082 CDS amplified from *M. capsulatus* (Bath) genomic DNA using primers oCAH1830/oCAH1831 and oCAH1834/oCAH1835, respectively, 3) a gentamicin-resistant gene amplified from pKD13Gm^R^ (42) using oCAH1832/oCAH1833, and 4) the pK18pheS suicide plasmid (43) linearized by PCR using oCAH576/oCAH577. To generate 3XFLAG epitope-tagged SmbP, the MCA1082 gene was amplified using primers oCAH1824/oCAH1825 and assembled with the inducible plasmid pCAH01(44) linearized by PCR using oCAH1826/oCAH3, incorporating the 3XFLAG sequence on the C-terminus of SmbP. The SmbP promoter (P_*smbP*_) reporter plasmid was constructed by replacing the P_*mmoX*_ promoter region of pQP_*mmoX*_-*sfgfp* (40) with a 242 bp intergenic region upstream of the MCA1082 CDS amplified with primers oCAH2082/oCAH2083 presumed to contain the *smbP* promoter. All plasmids were purified from *E. coli* DH10B using the Monarch Plasmid Miniprep Kit and sequence verified prior to *E. coli* S17 transformation and transfer to *M. capsulatus* via conjugation.

#### M. capsulatus (Bath) 3xFLAG SmbP1 large scale expression and purification

For biochemical experiments, *M. capsulatus* (Bath) 3xFLAG SmbP1 was first grown on NMS plates at 45 °C to obtain methanotroph cell mass. The cell mass was used to inoculate 50 mL and 1 L cultures before moving to a 12 L fermentor (New Brunswick) in NMS medium. All cell cultures contained 25 µg/mL kanamycin and 0.2 µg/mL anhydrotetracycline (aTc) and were fed with methane and air in 1:3 ratio. The cells were harvested once the OD reached ∼6.8 by centrifuging at 12000 x g for 30 min at 4 °C and stored at -80 °C. 10 g cells were resuspended in lysis buffer (50 mM Tris-HCl, pH 7.4, 150 mM NaCl, 1 mM EDTA) and sonicated using1/3 s on /off cycles, with an amplitude of 25% for 3 min. The lysate was then centrifuged at 21000 x g for 15 min, and the supernatant was loaded onto an anti-FLAG M2 affinity column pre-equilibrated with wash buffer (50 mM Tris-HCl, pH 7.4, 150 mM NaCl). Multiple passes over the column at 2 mL/ min were performed to improve the binding efficiency followed by a wash step and competitive elution with 3xFLAG peptide (200 µg/mL) in wash buffer. The protein was concentrated using 3 kDa MWCO filters and loaded onto a Superdex 75 Increase 10/300 GL size exclusion column (Cytiva) for further purification. The purity of the protein was verified using 16% Tris-Tricine SDS-PAGE. 15 μL of the protein sample was mixed with 5 μL of the loading dye and heated at 90 °C for 10 min. 12 μL of each sample was loaded on the gel and run at 180 V for 45 min. A band at ∼10 kDa was confirmed to be SmbP by a Western blot using an anti-FLAG M2 FITC mouse monoclonal antibody (Fig. S4).

#### Recombinant protein expression and purification of SmbP

Genes encoding C-terminally strep tagged (WSHPQFEK) SmbP1 (MCA1082), its variants, *N. europaea* SmbP (NE2461), and Methylosinus trichosporium OB3b SmbP (MettrDRAFT_0861) were purchased from GenScript, cloned into the pET-30a (+)vector with a PelB sequence, and transformed into BL21-Gold (DE3) competent cells. The cells were incubated on ice for 30 min followed by mixing of 2 µL of the plasmid vector with 50 µL of the competent cells gently and incubation on ice for another 30 min. The cells were then subjected to heat shock for 45 s at 42 °C and further incubated on ice for about 5 min. Cells were recovered with 400 µL SOC medium and incubated for 1 h at 37 °C at 200 rpm. 35 µL of cells were then plated on kanamycin LB agar plates, grown overnight at 37 °C, and single colonies were obtained. The cells were inoculated into 10 mL LB media containing 50 mg/mL kanamycin, and this starter culture was grown at 37 °C at 180 rpm overnight. The next day, 1 L secondary culture was prepared, supplemented with 50 mg/mL kanamycin, inoculated with ∼10 mL primary culture, and grown for 3-4 h. The culture was then induced with 1 mM (final concentration) isopropyl-β-D-1-thiogalactopyranoside (IPTG) after the OD_600_ reached ∼0.4-0.6, and grown for 12-16 h at 20°C at 200 rpm. An uninduced control without IPTG was also grown. The induced cells were then harvested at 4 °C by centrifuging at 12000 x g or 10 min, and stored at -80° C.

Periplasmic extraction was performed to isolate SmbP, and 5 g cells were incubated for 40 min with 50 mL periplasmic extraction buffer (200 mM Tris-HCl, 20 % sucrose, 2 mM EDTA, pH 8.0) in the presence of 0.5 mg/mL lysozyme with gentle stirring at 4 °C. The lysate was then centrifuged at 8,000 x g for 15 min at 4 °C. The supernatant was filtered with a 0.22 µm syringe filter, and the sample was loaded on 5 mL Strep-trap^tm^ HP column pre-equilibrated with wash buffer (100 mM Tris-HCl, pH 8.0, 150 mM NaCl, 1 mM EDTA, pH 8.0) at 1 mL/ min using a peristaltic gradient pump (Pharmacia) followed by washing with 5 column volumes (20 mL) of wash buffer to remove any unbound proteins. The protein was then eluted with ∼15 mL elution buffer (100 mM Tris-HCl, pH 8.0,150 mM NaCl, 1 mM EDTA, pH 8.0, 2.5 mM desthiobiotin). The eluted protein was concentrated to ∼1 mL using a 3 kDa MWCO filter, and the sample was loaded onto a size-exclusion chromatography (SEC) column (Superdex 75 Increase 10/300 GL) and eluted using 50 mM MES, pH 6.8 (chelexed) at 0.5 mL/min on a Cytiva ÄKTA pure FPLC instrument and its identity confirmed by SDS-PAGE.

#### Copper loading and analysis

Apo SmbP was incubated with 2.5 equivalents of CuSO_4_·5H_2_O (100 mM stock) for 1-2 h at 4 °C. The sample was then desalted to remove any unbound copper using a PD10 column (Cytiva) and concentrated using 3 kDa MWCO filters. UV-vis spectra were recorded on an Agilent 8454 spectrophotometer. All samples were prepared in 50 mM MES buffer at pH 6.8.

Samples for ICP-MS analysis were prepared by digesting 66 µL of a 100 µM copper-loaded SmbP sample with 200 µL of 100% nitric acid (TMG) and 50 µL of 30% hydrogen peroxide (TMG). Samples were incubated at 65 °C for 12 h to facilitate complete digestion. Following digestion, samples were diluted to a final volume of 5 mL using metal-free water. Elemental composition was subsequently quantified using an iCAP Q ICP-MS (Thermo Fisher Scientific) at the Northwestern Quantitative Bioelemental Imaging Facility (QBIC).

The Bcs titration was performed using published protocols (26, 45). Briefly, apo SmbP was treated with 15 µM Cu(I) to obtain Cu(I)-bound SmbP. Bcs^2-^ was then gradually titrated into the solution and stirred for 10-15 min, which led to an increase in absorbance at 483 nm due to the formation of [Cu(Bcs)_2_]^3-^ (ε_483_= 13,300 M^-1^cm^-1^). The formation of [Cu(Bcs)_2_]^3-^ was plotted against the equiv. of Bcs^2-^ added. Plots of [Cu(Bcs)_2_]^3-^ versus the ratio of total [SmbP] and [Cu-SmbP] were generated to determine the binding affinity (*K*_d_) of Cu(I) for SmbP according to equation (i) where *β*_*2*_ = 10^19.8^ M^-2^ for [Cu(Bcs)_2_]^3-^. The assay was performed under strict anaerobic conditions in a Coy chamber.

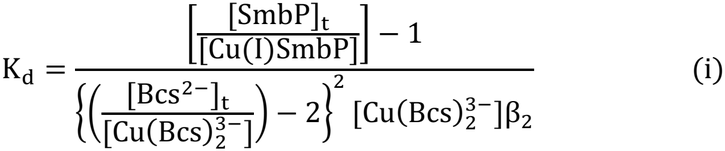

#### Electrochemistry

Protein film voltammetry (PFV) was performed using a pyrolytic graphite electrode (PGE) as the working electrode, Ag/AgCl as the reference electrode, and Pt wire as the counter electrode. 10 µL of Cu-SmbP was physically adsorbed onto the PGE with 6 µL of polymyxin B to facilitate adsorption, dried under a gentle stream of N_2,_ and cyclic voltammograms were recorded. At least 30 repeated CV cycles show the stability of the protein on the electrode surface (Fig. S17*A*). CV scans at different scan rates were recorded and a plot of anodic and cathodic peak currents follow a linear dependence with scan rates suggesting the process is surface controlled (Fig. S17*B, C*). All experiments were performed in 80 mM mixed buffer (20 mM MES, 20 mM HEPES, 20 mM Tris, and 20 mM sodium acetate) at pH 6.8, with 100 mM KCl as the supporting electrolyte at room temperature. The potentials were measured against Ag/AgCl and then converted to the standard hydrogen electrode (SHE). Using the redox potential of Cu-SmbP, the Cu(II) binding affinity was determined according to the Nernst equation (ii).

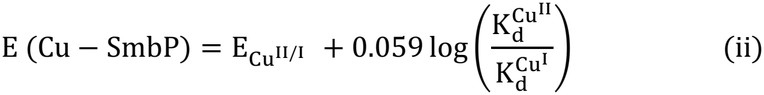

#### CD spectroscopy

CD spectra were recorded on a JASCO J-1500 spectrometer under constant flow of liquid N_2_ using a 1 cm path length cuvette. 20 µM SmbP1 samples were prepared in 5 mM MES buffer, pH 6.8. Thermal unfolding experiments were performed by monitoring the CD signal at 222 nm with a Peltier temperature-controlled cell in the temperature range of 20-90 °C.

#### Size exclusion chromatography with multi-angle light scattering (SEC-MALS)

The molecular masses of SmbP1 samples at two different protein concentrations (3 mg/mL and 14 mg/mL) were determined by SEC-MALS. Analyses were performed using an Agilent LC 1260 Infinity HPLC system with DAD UV-Vis detector. UV traces were collected at 230, 260, and 280 nm (each with 4 nm BW) and the molecular weight was determined using MALS. Varying concentrations of SmbP1 in 20 mM MES, pH 6.8 (100 μL sample size) were injected onto a pre-equilibrated Superdex™75 Increase (Cytiva) SEC column at a flow rate of 0.4 mL/min at room temperature. The column was equilibrated overnight in SEC buffer at 0.1 mL/min, and the flow rate was gradually ramped up to 0.4 mL/min. The entire system was then equilibrated for 2 h at this flow rate prior to the SEC runs. The Astra 8.2 software suite (Wyatt Technology) was used to process the data and calculate the Mw (average molar mass) for each eluting species. A first order Zimm fit was used for the Mw calculation.

#### EPR spectroscopy

Continuous wave (CW) X-band EPR spectra were collected on a modified Bruker ESP-300 spectrometer with a custom program for data acquisition. A liquid helium flow Oxford Instruments ESR-900 cryostat was used for temperature control. Spectra were recorded with the following conditions: microwave frequency, 9.356 GHz; microwave power, 200 μW; 8.0 G modulation amplitude; 100 second scan time; time constant, 320 ms; temperature, 30.0 K. Recorded spectra were normalized by their double-integral. Signal averaging of up to 8 transients were used when necessary.

#### X-ray absorption spectroscopy data collection and analysis

Cu K-edge XAS data was collected at beamline 7-3 of the Stanford Synchrotron Radiation Lightsource (SLAC National Accelerator Laboratory, Menlo Park, CA), with the accelerator ring operating at 500mA in continuous top-off mode. Excitation energy selection at this beamline is achieved using a liquid nitrogen-cooled Si(220) monochromator, detuned 50% to reject harmonic wavelengths and calibrated to the Cu K-edge energy (8980.3 eV) using an elemental Cu foil between the 2^nd^ and 3^rd^ ionization chambers. Samples were placed in a 10 K He cryostat during data collection. Data were collected in fluorescence mode using a 30-element Ge detector to a value of k = 13.

A 100 μL sample of 1.6 mM SmbP1 in Chelex-treated MES buffer pH 6.8 with 20% ethylene glycol as a cryoprotectant was loaded into a 3D-printed PLA sample holder. Empirical radiation damage studies (Fig. S18) showed photoreduction of Cu(II)-SmbP1 as a function of radiation dose, as is typical for Cu(II). The damage trajectory over the course of 8 EXAFS scans shows that at the beginning of the second scan, a minority fraction of the spectrum has converted to the final damaged spectrum. As such, only the first scans on unexposed spots of frozen sample were averaged. and the final data represents an average of 3 scans. A 0.75 mm by 6 mm unfocused beam was used. Beamline 7-3 is equipped with shutters to minimize exposure of the sample to radiation during motor step movements, and an Al foil placed between the beam slit and the first ionization chamber was used to further attenuate the beam and slow radiation damage.

Data reduction and EXAFS simulations were carried out in larch using FEFF8 (46, 47). A linear pre-edge function and cubic polynomial post-edge function were used for normalization and the initial E_0_ set to 8995 eV. An Rbkg value of 1.1 was used for background subtraction and k^2^ weighting was used. EXAFS simulations were conducted over the range of R = 1.1-5 by first setting interatomic path distances and Debye-Waller factors to chemically reasonable initial guesses. Interatomic distances were then unconstrained to refine in the fitting routine, followed by Debye-Waller factors, and then all parameters were allowed to float freely, including a E_o_ variable shared by all paths. The two His ligands were treated as degenerate, and additional N/O shells are defined as “short” or “long” based on initial guesses for Cu-ligand distances (1.9 Å vs. 2.3 Å, see Table S2 for a full list of parameters). The amplitude reduction factor (S_o_^2^) was set to 1 for all simulations and not refined.

#### SmbP promoter activity and intracellular copper content under copper-replete and -deplete conditions

To evaluate SmbP1 promoter activity, *M. capsulatus* (Bath) strains harboring the P_*smbP1*_ promoter- or the sMMO hydroxylase gene promoter (P_*mmoX*_)-*sfgfp* reporter plasmids were cultivated in liquid NMS medium with 0 µM, 5 µM, or 25 µM Cu to ∼ OD_600_ 1. 200 µL of culture was transferred to a 96-well microplate, and sfGFP fluorescence (ex_465nm_, em_510nm_, gain 50) and optical density (A_600nm_) were measured with a BioTek Synergy Mx microplate plate reader. Raw fluorescence values were normalized to cell density before calculating relative fluorescence by comparing to the normalized fluorescence in 5 µM Cu NMS. Intracellular copper content was measured as described previously (17).

#### Gene expression analysis

Quantitative reverse-transcription PCR (qRT-PCR) was used to determine gene expression in cells cultivated in NMS with varying copper concentrations. qPCR primers (Table S4) were designed using the PrimerQuest™ Tool (Integrated DNA Technologies). RNA was isolated from logarithmic growth phase cells (OD_600_ ∼ 0.5) using the Roche High Pure RNA isolation kit following the manufacturer’s instructions (Roche). cDNA was synthesized from 1 µg RNA with the Superscript™ IV Vilo™ reverse transcriptase kit following the manufacturer’s instructions (Invitrogen), which was used as a template in 10 µL qPCR reactions with Powertrack™ SYBR Green master mix (Applied Biosystems) following the manufacturer’s recommended template, primer input, and cycling conditions in a QuantStudio™ 3 qPCR system (Applied Biosystems). Target gene cycle threshold (Ct) values were normalized to the *rpoD* gene Ct value, encoding the primary RNA polymerase holoenzyme sigma factor, σ^70^. Relative gene expression was calculated using the ΔΔCt method normalized to the average target ΔCt in wild-type *M. capsulatus* (Bath).

## Supporting Information

This article contains supporting information.

## Acknowledgements

Use of the Stanford Synchrotron Radiation Lightsource, SLAC National Accelerator Laboratory, is supported by the U.S. Department of Energy, Office of Science, Office of Basic Energy Sciences under Contract No. DE-AC02-76SF00515. The SSRL Structural Molecular Biology Program is supported by the DOE Office of Biological and Environmental Research, and by the National Institutes of Health, National Institute of General Medical Sciences (P30GM133894). The contents of this publication are solely the responsibility of the authors and do not necessarily represent the official views of NIGMS or NIH.

## Funding and additional information

This work was supported by NIH grants R35GM118035 (A.C.R.), T32GM008382 (J.M.A.), R01GM111097 (B.M.H.), and R35GM16350 (B.M.H.), NSF grant #2441696 (C.A.H), and Auburn University start-up funds (K.W.R.). SEC-MALS instrumentation is funded by NIH S10 grant #1S10OD032342 and the use of the Keck Biophysics Facility, a shared resource of the Robert H. Lurie Comprehensive Cancer Center of Northwestern University supported by the NCI Cancer Center Grant #P30 CA060553.

## Author Information

**Divyansh Prakash** - Departments of Molecular Biosciences and Chemistry, Northwestern University, Evanston, Illinois 60208, United States;

**José M. Ayala** - Departments of Chemistry and Molecular Biosciences, Northwestern University, Evanston, Illinois 60208, United States;

**Jessica M. Henard** - Departments of Biological Sciences and BioDiscovery Institute, University of North Texas, Denton, Texas, 76203, United States;

**Jordan D. Chang** - Departments of Chemistry and Molecular Biosciences, Northwestern University, Evanston, Illinois 60208, United States;

**Caitlin D. Palmer** - Departments of Chemistry and Molecular Biosciences, Northwestern University, Evanston, Illinois 60208, United States;

**Hemanthie W. Thantherige** - Departments of Chemistry and Biochemistry, Auburn University, Auburn, Alabama, 36849, United States;

**Yunqiao J. Gan** - Departments of Chemistry and Molecular Biosciences, Northwestern University, Evanston, Illinois 60208, United States;

**Peter E. Doan** - Departments of Chemistry and Molecular Biosciences, Northwestern University, Evanston, Illinois 60208, United States;

**Brian M. Hoffman** - Departments of Chemistry and Molecular Biosciences, Northwestern University, Evanston, Illinois 60208, United States;

**Katherine W. Rush** - Departments of Chemistry and Biochemistry, Auburn University, Auburn, Alabama, 36849, United States;

\***Calvin A. Henard** - Departments of Biological Sciences and BioDiscovery Institute, University of North Texas, Denton, Texas, 76203, United States;

\***Amy C. Rosenzweig** - Departments of Molecular Biosciences and Chemistry, Northwestern University, Evanston, Illinois 60208, United States;

