## Supporting Information for "Biochemical and functional characterization of a small metal-binding protein from methane-oxidizing bacteria"

Running title: *SmbP from methane-oxidizing bacteria*


Divyansh Prakash,[1] José M. Ayala,[1] Jessica M. Henard,[2] Jordan D. Chang,[1] Caitlin D. Palmer,[1] Hemanthie W. Thantherige,[3] Yunqiao J. Gan,[1] Peter E. Doan,[1] Brian M. Hoffman,[1] Katherine W. Rush,[3] Calvin A. Henard,[2,*] and Amy C. Rosenzweig[1,*]

[1]Departments of Molecular Biosciences and Chemistry, Northwestern University, Evanston, IL, 60208, USA

[2]Department of Biological Sciences and BioDiscovery Institute, University of North Texas, Denton, TX, 76203, USA

[3] Departments of Chemistry and Biochemistry, Auburn University, Auburn, AL, 36849, USA

*To whom correspondence should be addressed: Calvin A. Henard, Email: calvin.henard@unt.edu; Amy C. Rosenzweig, Email: amyr@northwestern.edu

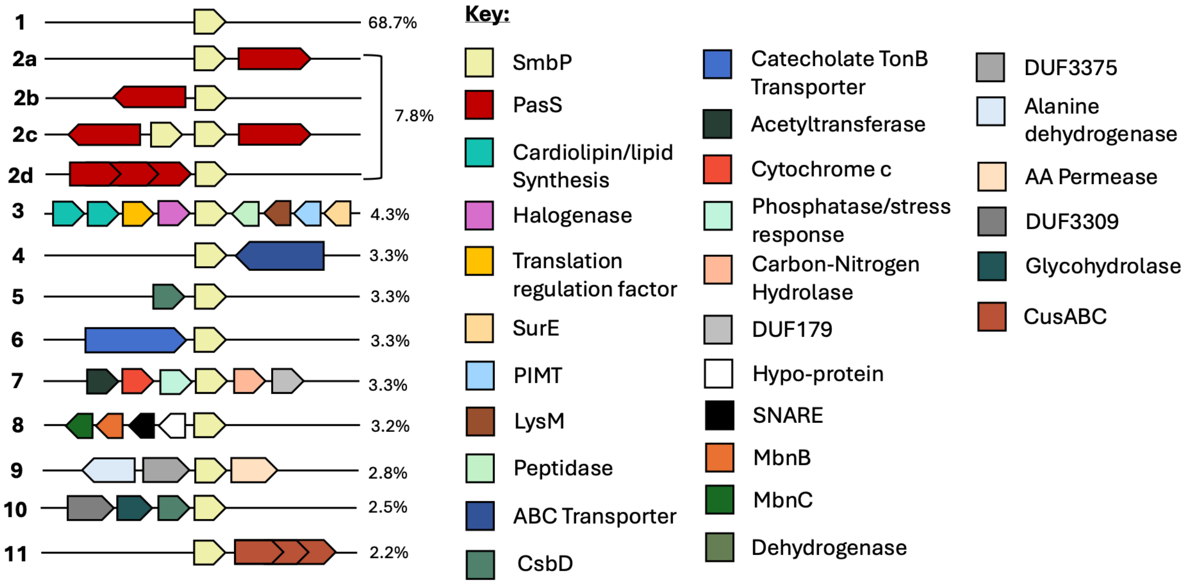


**Figure S1.** SmbP genome neighborhoods accounting for ≥ 2% of the *smbp* genes. Most genes encoding SmbP (68.7%) are not found in operons.

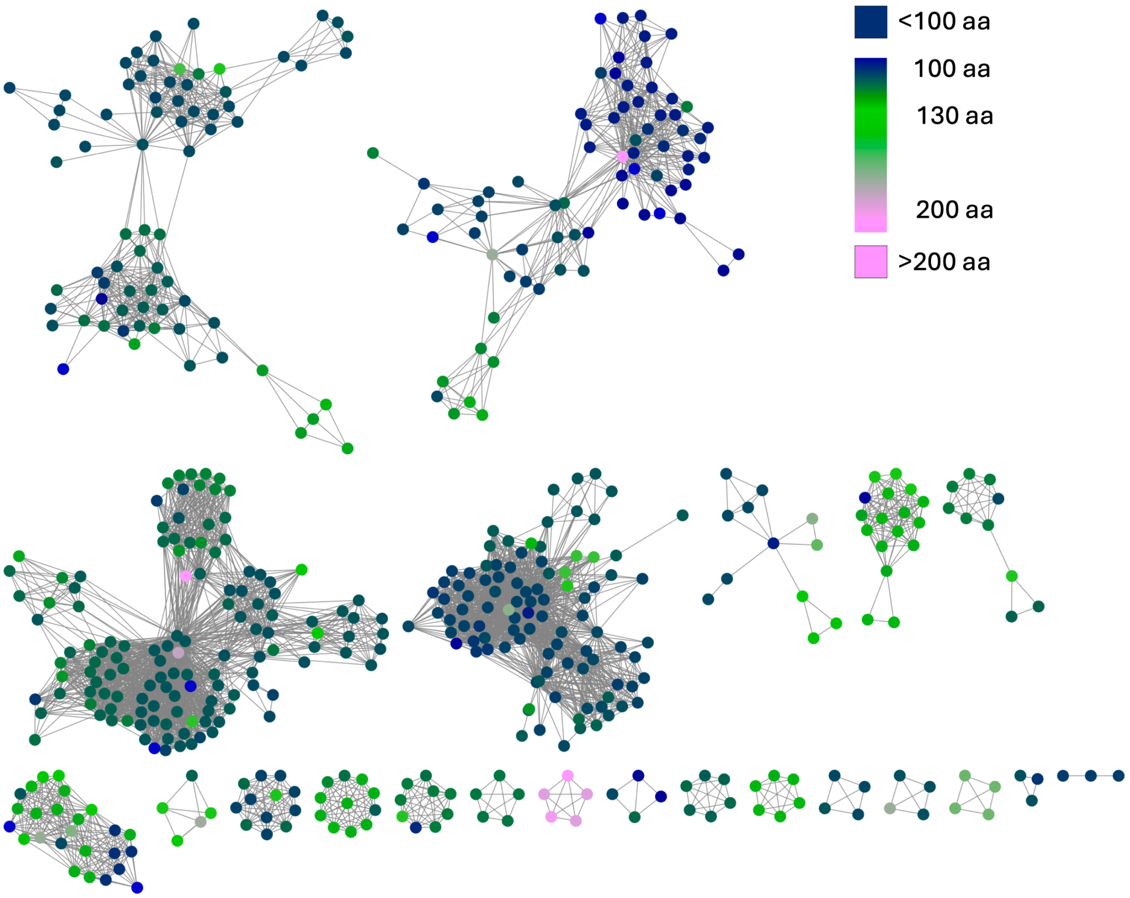


**Figure S2.** Sequence similarity network (SSN) for SmbP homologs colored based on sequence length. The SSN was generated using the EFI-EST network generation tool with 599 repnode sequences (830 total sequences), E-value: 25 at 100% identity.

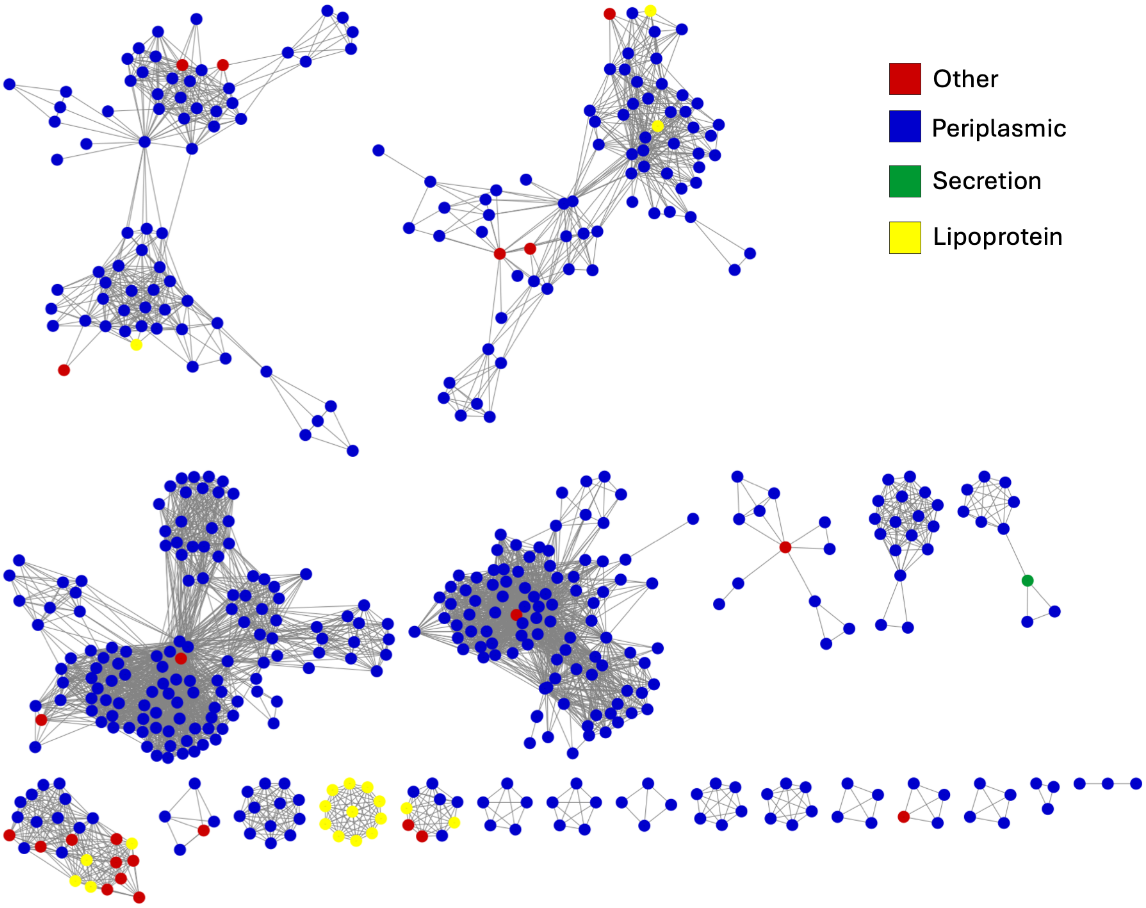


**Figure S3.** SSN colored of SmbP homologs colored based on the type of signal sequence. The SSN was generated using the EFI-EST network generation tool with 599 repnode sequences (830 total sequences), E-value: 25 at 65% identity.

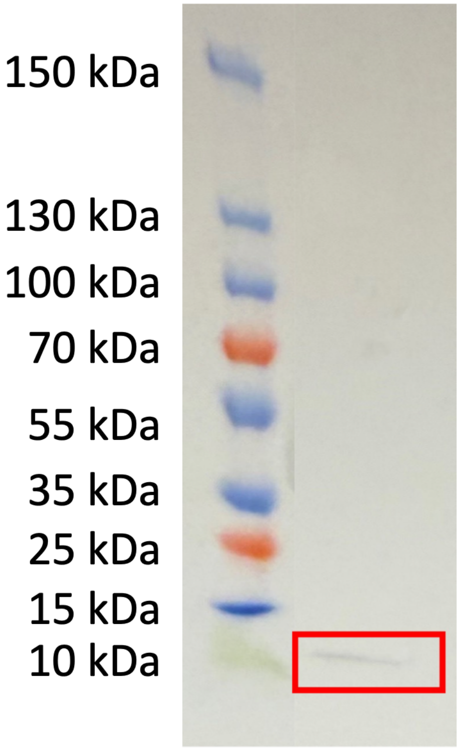


**Figure S4.** Western blot of 3xFLAG-tagged SmbP1 isolated from *M. capsulatus* (Bath) with a molecular weight of ~10.5 kDa. The protein (red box) was detected using an anti-FLAG M2 FITC mouse monoclonal antibody.

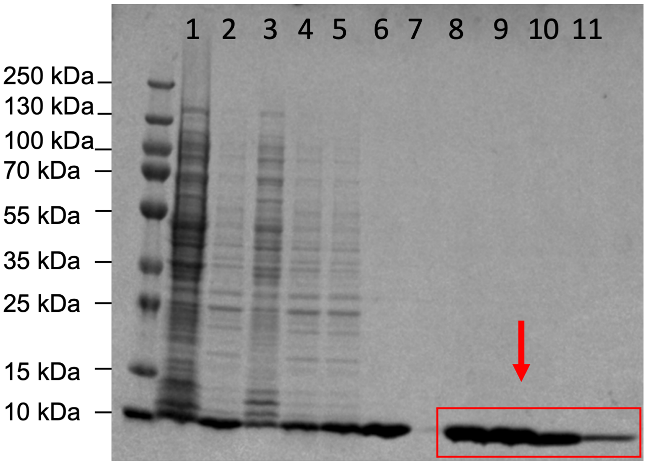


**Figure S5.** SDS-PAGE of *M. capsulatus* (Bath) SmbP1 expressed in *E. coli* with a Strep tag having a molecular weight of ~10 kDa. The bands correspond to the cell lysate (lane 1), loading flow through (lane 2), wash flow-through (lane 3), elution with desthiobiotin (lanes 4-6), and elution after size exclusion chromatography (lanes 7-11). Purified fractions are indicated by red arrow and red box.

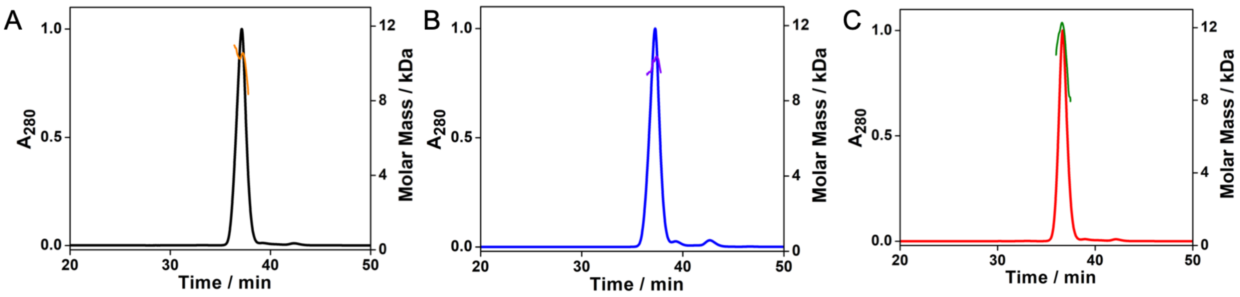


**Figure S6.** SEC- MALS elution profile for (*A*) heterologously expressed apo-SmbP1, (*B*) Cu(II)-bound 3xFLAG SmbP1, and (C) heterologously expressed Cu(II)-SmbP1 at 3 mg/mL, monitored at 280 nm. The peak eluting at ~37 min corresponds to a molecular mass of ~10.9 kDa ± 6.2% and a polydispersity index of 1.0 ± 9.4% for (*A*), molecular mass of ~10.5 kDa ± 0.1% and polydispersity index of 1.0 ± 0.049% for (B) and a molecular mass of 10.9 kDa ± 21.3% and a polydispersity index of 1.0 ± 31.1% for (C).

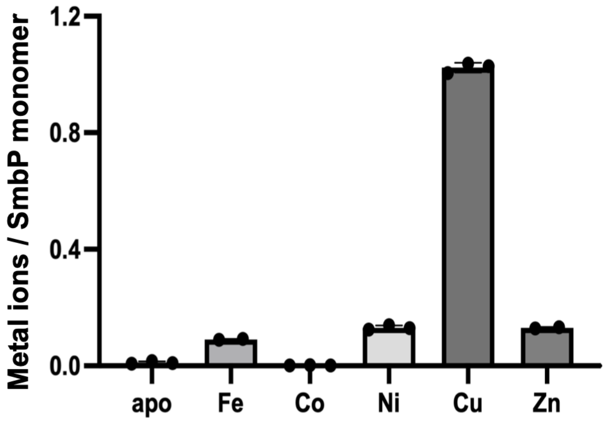


**Figure S7.** ICP-MS analysis of heterologously-expressed *M. capsulatus* (Bath) SmbP1 samples after incubation with three equivalents of divalent metal ions for 2 h, followed by desalting using a PD10 column. The error bars represent n=3 replicates, each performed independently.

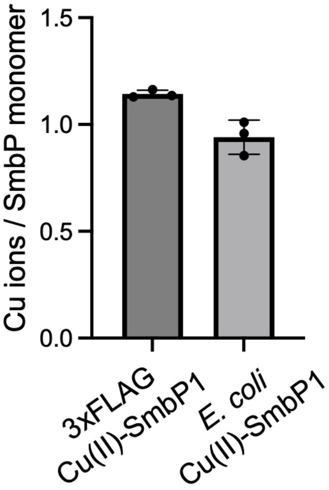


**Figure S8.** ICP-MS analysis of 3xFLAG Cu(II)-SmbP1 (native-like) sample from *M. capsulatus* (Bath) and Cu(II)-SmbP1 recombinantly expressed in *E. coli*, incubated with 3 equivalents copper for 2 h, followed by desalting using a PD10 column. The error bars represent n≥2 biological replicates, each performed in triplicate; the triplicates were then averaged.

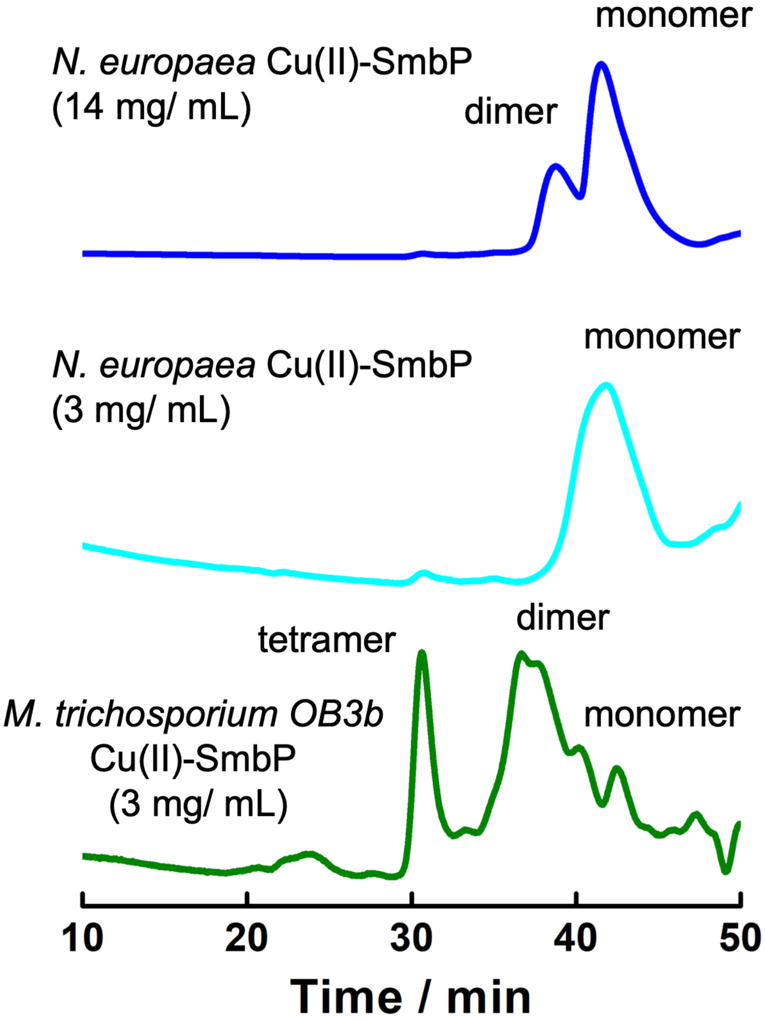


**Figure S9.** SEC trace for Cu(II)-bound SmbP homologs from *N. europaea* at 14 mg/mL (blue), 3 mg/mL (cyan) and *M. trichosporium* OB3b at 3 mg/ mL (green)

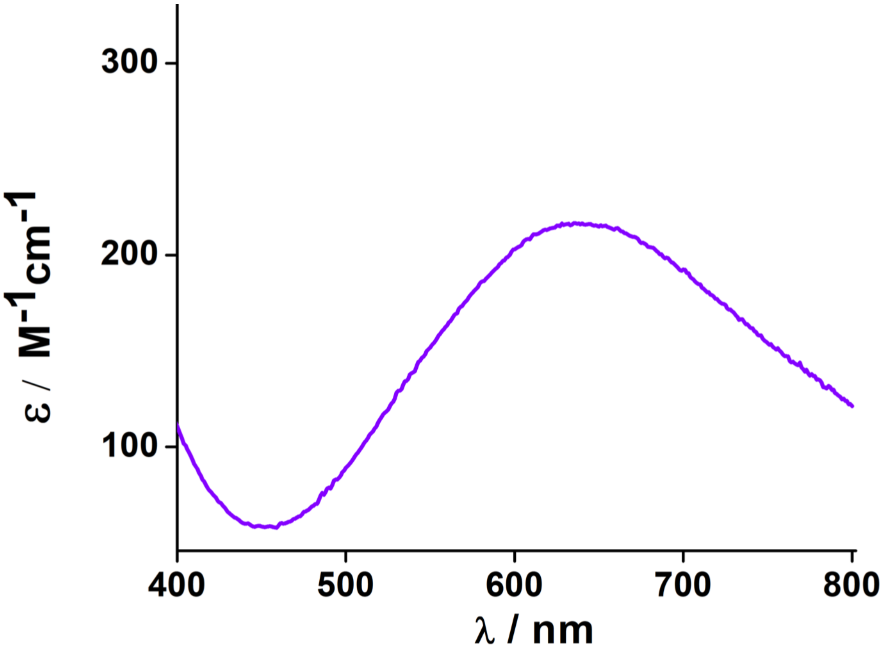


**Figure S10.** Electronic absorption spectrum showing d-d absorption band for Cu(II)-SmbP from *N. europaea* at 635 nm.

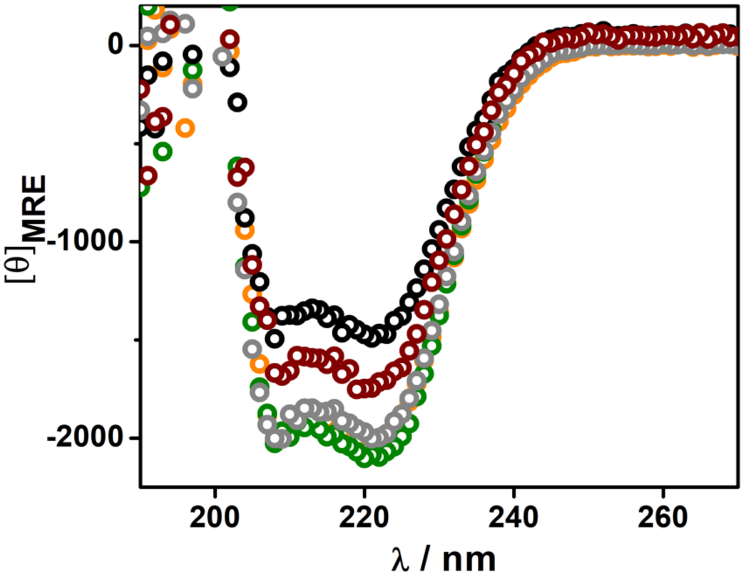


**Figure S11.** CD spectra for SmbP1 variants 1(black), 2 (green), 3 (wine), 4 (gray), and 5 (orange) recorded in 5 mM MES, pH 6.8, at room temperature.

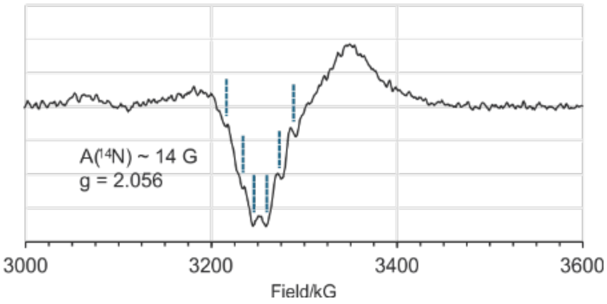


**Figure S12.** Numerical derivative of SmbP1 WT EPR in the perpendicular region showing a set of $^{14}N$ HFI of approximately 14 G centered near g = 2.056. These are consistent with $^{14}N$ HFI from Cu(II)-imidazole complexes. Experimental conditions: temperature, 30.0 K; microwave frequency, 9.364 GHz; microwave power, 200 mW; modulation amplitude, 6.3 G; filter, 320 ms; scan time, 120 s; 4 scans averaged.

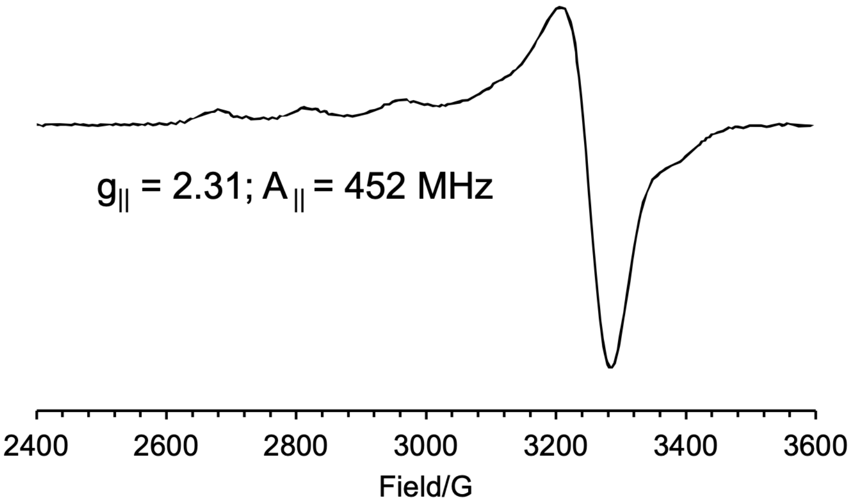


**Figure S13.** EPR spectrum of *N. europaea* Cu(II)-SmbP recorded at pH 6.8. Experimental conditions: temperature, 30.0 K; microwave frequency, 9.364 GHz; microwave power, 200 mW; modulation amplitude, 6.3 G; filter, 320 ms; scan time, 120 s; 4 scans averaged.

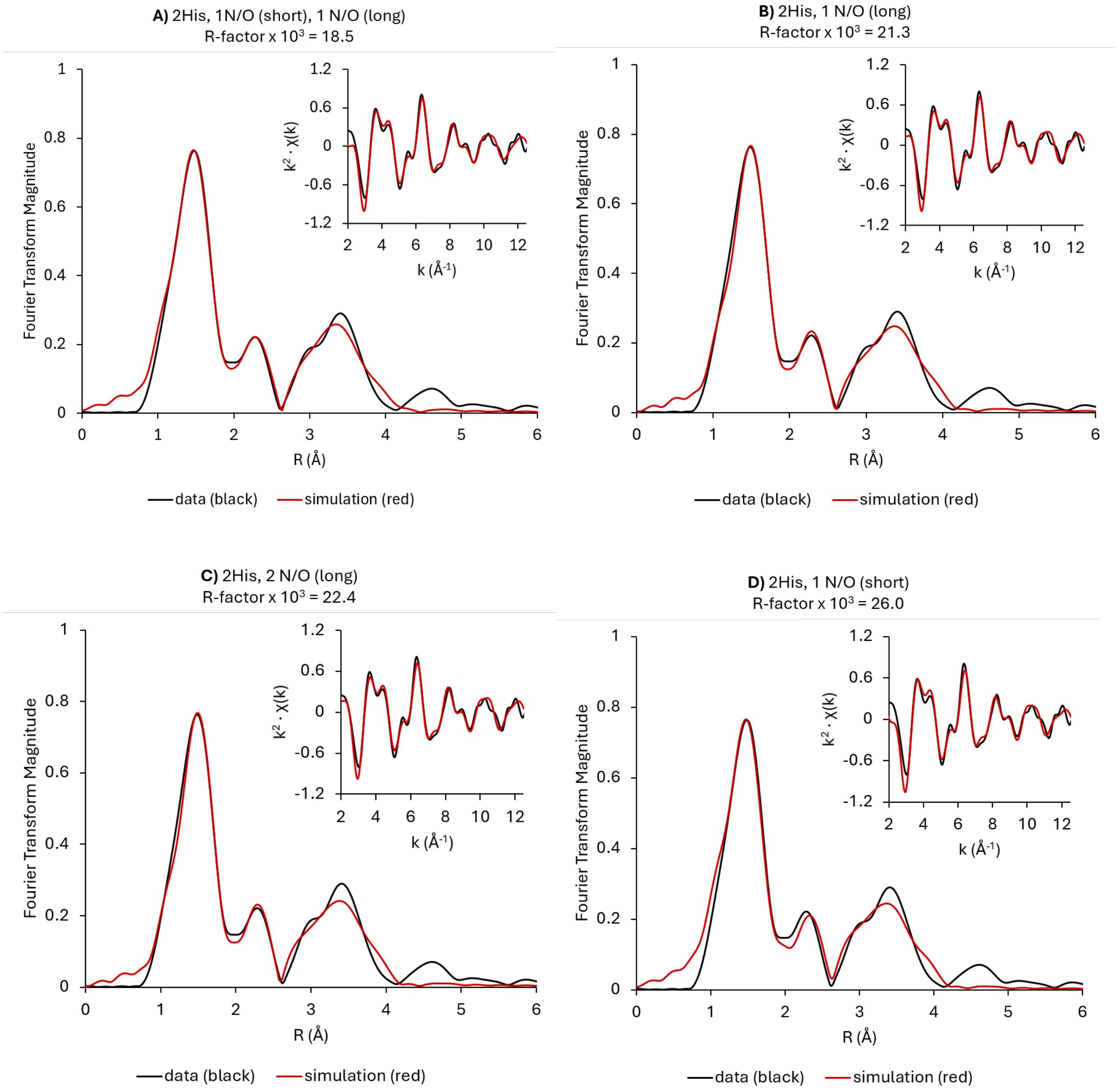


**Figure S14.** EXAFS data and the simulated fits shown as Fourier transforms in R-space and $k^2$-weighted EXAFS in k-space inset. Experimental data are in black and simulations are shown in red. Full parameters can be found in **Table S2** for models with the following ligand sets: (*A*) 2 His, 1 N/O (short), 1 N/O (long); (*B*) 2 His, 1 N/O (long); (*C*) 2 His, 2 N/O (long); (*D*) 2 His, 1N/O (short). Note that data are not phase corrected.

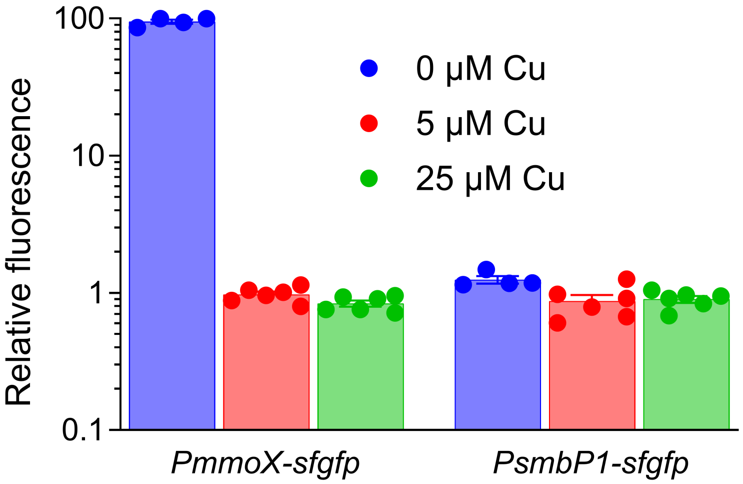


**Figure S15.** Soluble methane monooxygenase ($P_{mmox}$) and SmbP1 ($P_{smbP1}$) gene promoter activity in *M. capsulatus* (Bath) cultivated in NMS with 0, 5, or 25 µM Cu.

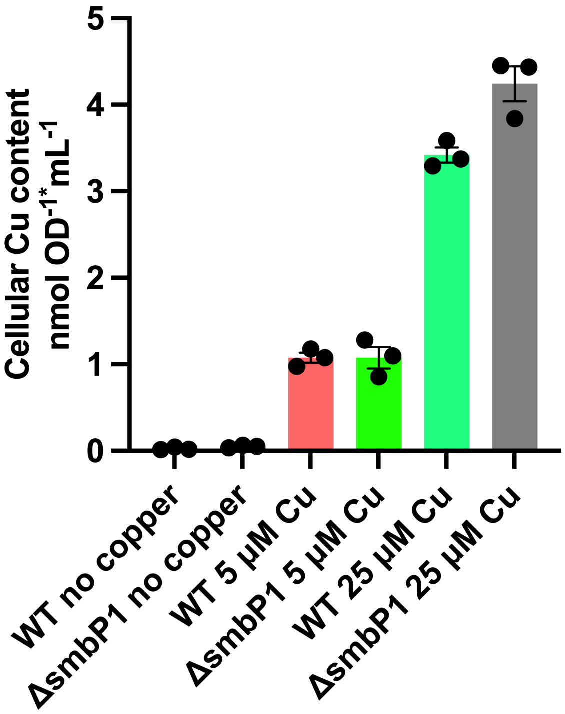


**Figure S16.** Intracellular Cu content of *M. capsulatus* (Bath) WT SmbP1 and knock-out strains grown at 0, 5, and 25µM external Cu concentrations determined using ICP-MS analysis.

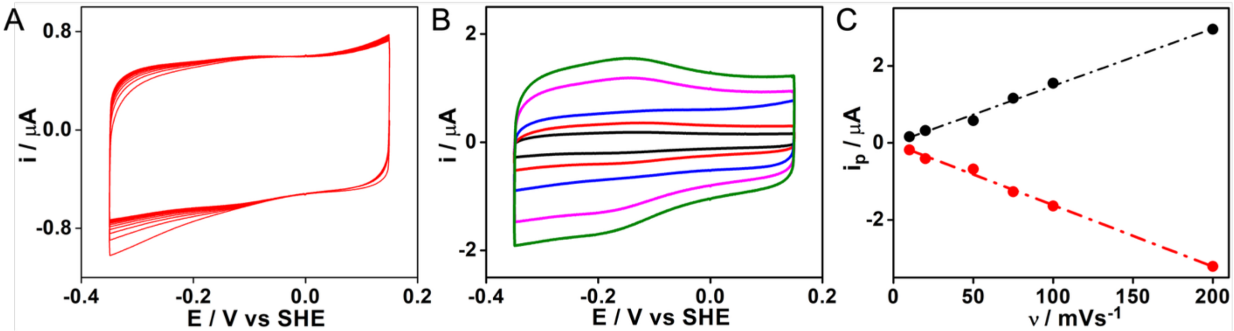


**Figure S17.** Analysis of Cu SmbP CV collected at different scan rates. (A) 30 repeated CV scans showing a stable protein film on the electrode. (B) CVs recorded at different scan rates (ν) = 10 (black), 20 (red), 50 (blue), 75 (magenta), and 100 (olive) mV $s^{-1}$ in 80 mM mixed buffer, pH 6.8. (B) The corresponding plot of anodic and cathodic peak currents follows a linear relationship with scan rate, indicating a surface-controlled process.

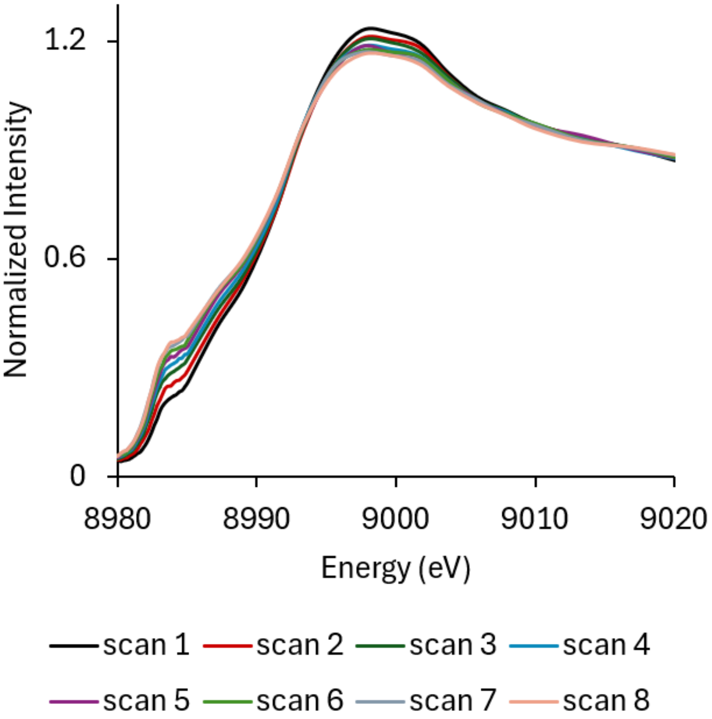


**Figure S18.** Radiation damage at the Cu K-edge. Spectral changes on a sample of Cu(II)-SmbP1 are readily apparent as a function of radiation dose over the course of eight scans to k = 13.

**Table S1.** SmbP sequences used in this study. Histidine residues are highlighted blue.

| **Gene ID** | **Sequence** |
| --- | --- |
| *M. capsulatus* (Bath)<br>MCA1082 (SmbP1) | MNVLNRGIIKGLLTAAFATMLGLSAAQAAEDHKAEALKHAE<br>AAVAAGNAAGVAEHAEAAKTHAAAANAEKKSPHYDAAITS<br>LNSAIEHGKMGHADIAKKSAEEAVTHLKAAP |
| *M. capsulatus* (Bath)<br>MCA2111 (SmbP2) | MKNDMNIFGLTLAVLVAATSPSLVLADEQGEEAIEDLEKAAQ<br>DSAKGATSKAAKELEDAEKHLIKENKTRPYAEPLKQISGDAP<br>KAEADRKAFRELKKAEKDAKKKVAGDAADEAKKALSDVKE<br>KEKAP |
| *N. europaea*<br>NE2461 | MKTTLIKVIAASVTALFLSMQVYASGHTAHVDEAVKHAEEAV<br>AHGKEGHTDQLLEHAKESLTHAKAASEAGGNTHVGHGIKHL<br>EDAIKHGEEGHVGVATKHAQEAIEHLRASEHKSH |
| *M. trichosporium*<br>OB3b<br>MettrDRAFT_0861 | MKFKSLALALVFGAFAFGSGQALADDRLDKTKYHVEEAITQ<br>AKLKDTGLLAYHADLALEKAESLQKFKPDPHLAEAITHIKAA<br>VEEGHADHLAPATEHAK<br>AALAELQQVAN |

**Table S2.** EXAFS parameters for alternative models (ranked by best goodness-of-fit metric).

***2His, 1N/O (short), 1N/O (long) model***

| *Path* | *N* | R (Å) | $\sigma^2$ (Å$^2$) | $\Delta E_0$ (eV) | R factor (x $10^3$) |
|---|---|---|---|---|---|
| *Cu-$N_\varepsilon$ (single scattering)* | 2 | 1.96 | 0.002 | 4.5 | 18.5 |
| *Cu-N/O (single scattering)* | 1 | 2.08 | 0.019 | | |
| *Cu-N/O (single scattering)* | 1 | 2.42 | 0.008 | | |
| *Cu…$C_\delta$ (single scattering)* | 4 | 2.88 | 0.011 | | |
| *Cu…$N_\varepsilon$…$C_\delta$ (multiple scattering)* | 8 | 3.10 | 0.023 | | |
| *Cu…$C_\gamma$/$N_\gamma$ (single scattering)* | 4 | 3.92 | 0.009 | | |
| *Cu…$N_\varepsilon$…$C_\gamma$/$N_\gamma$ (multiple scattering)* | 8 | 4.17 | 0.008 | | |

***2His, 1N/O (long) model***

| | N | R (Å) | $\sigma^2$ (Å$^2$) | $\Delta E_0$ (eV) | R factor (x $10^3$) |
|---|---|---|---|---|---|
| *Cu-$N_\varepsilon$ (single scattering)* | 2 | 1.96 | 0.001 | 3.9 | 21.3 |
| *Cu-N/O (single scattering)* | 1 | 2.46 | 0.008 | | |
| *Cu…$C_\delta$ (single scattering)* | 4 | 2.86 | 0.010 | | |
| *Cu…$N_\varepsilon$…$C_\delta$ (multiple scattering)* | 8 | 3.01 | 0.037 | | |
| *Cu…$C_\gamma$/$N_\gamma$ (single scattering)* | 4 | 3.94 | 0.010 | | |
| *Cu…$N_\varepsilon$…$C_\gamma$/$N_\gamma$ (multiple scattering)* | 8 | 4.16 | 0.007 | | |

***2His, 2N/O (long) model***

| | N | R (Å) | $\sigma^2$ (Å$^2$) | $\Delta E_0$ (eV) | R factor (x $10^3$) |
|---|---|---|---|---|---|
| *Cu-$N_\varepsilon$ (single scattering)* | 2 | 1.96 | 0.001 | 3.5 | 22.4 |
| *Cu-N/O (single scattering)* | 2 | 2.49 | 0.015 | | |
| *Cu…$C_\delta$ (single scattering)* | 4 | 2.85 | 0.009 | | |
| *Cu…$N_\varepsilon$…$C_\delta$ (multiple scattering)* | 8 | 2.95 | 0.040 | | |
| *Cu…$C_\gamma$/$N_\gamma$ (single scattering)* | 4 | 3.96 | 0.012 | | |
| *Cu…$N_\varepsilon$…$C_\gamma$/$N_\gamma$ (multiple scattering)* | 8 | 4.16 | 0.006 | | |

***2His, 1N/O (short) model***

| | N | R (Å) | $\sigma^2$ (Å$^2$) | $\Delta E_0$ (eV) | R factor (x $10^3$) |
|---|---|---|---|---|---|
| *Cu-N/O (single scattering)* | 1 | 1.90 | 0.018 | 2.1 | 26.0 |
| *Cu- $N_\varepsilon$ (single scattering)* | 2 | 1.96 | 0.002 | | |
| *Cu…$C_\delta$ (single scattering)* | 4 | 2.88 | 0.008 | | |
| *Cu…$N_\varepsilon$…$C_\delta$ (multiple scattering)* | 8 | 3.07 | 0.012 | | |
| *Cu…$C_\gamma$/$N_\gamma$ (single scattering)* | 4 | 4.11 | 0.039 | | |
| *Cu…$N_\varepsilon$…$C_\gamma$/$N_\gamma$ (multiple scattering)* | 8 | 4.15 | 0.006 | | |

**Table S3.** Strains and plasmids.

| Name | Description | Source |
| --- | --- | --- |
| Strains | | |
| *Methylococcus capsulatus* (Bath) | Wild type | Lab stock |
| $\Delta MCA1082::Gm^R$ | *M. capsulatus* (Bath) *smbP1* (MCA1082) knockout | This study |
| *E. coli* str. DH10B | F- *mcrA* Δ(*mrr-hsdRMS-mcrBC*) Φ80*lacZΔM15* Δ*lacX74* *recA1* *endA1* *araD139* Δ(*ara leu*) 7697 *galU galK rpsL nupG* λ- | Zymo Research |
| *E. coli BL21 Gold* | | |
| Plasmids | | |
| pET30::*smbP1*-strep | | This study |
| pCAH01::*smbP1*-3xFLAG | Broad-host-range plasmid for inducible expression of 3xFLAG-tagged SmbP1 (MCA1082) | This study |
| pCAH01::*smbP2*-3xFLAG | Broad-host-range plasmid for inducible expression of 3xFLAG-tagged SmbP2 (MCA2111) | This study |
| pK18mobpheS:: Δ*MCA1082* | Plasmid for marker exchange mutagenesis of *smbP1* (MCA1082) | This study |

**Table S4.** Primers[a]

| Primer # | Sequence | Target |
| --- | --- | --- |
| **$P_{smbP}$ promoter-probe plasmid** | | |
| oCAH2082 | aggcatgttccgcgtccttgcaataCTTCAAACCCCTCGAAATATTATGATG | MCA1082promoter_pQ F |
| oCAH2083 | tgaaaagttcttctcctttgctcatCGTGCTTCCCTCCTCTCG | MCA1082 promoter_pQ R |
| oCAH249 | ATGAGCAAAGGAGAAGAAC | sfgfp F |
| oCAH246 | TATTGCAAGGACGCGGAAC | pQCH_rev |
| **MCA1082 (*smbP1*) KO plasmid** | | |
| oCAH1830 | acagctatgacatgattacgaattcCAAGCCATCGATGGCCGAC | MCA1082 UP F_pK18 |
| oCAH1831 | agctccagcctacacCGTGCTTCCCTCCTCTCG | MCA1082 UP R_pKD13 |
| oCAH1832 | gaggagggaagcacgGTGTAGGCTGGAGCTGCTTC | pKD13 F_MCA1082 UP |
| oCAH1833 | aacccgacttccgtcATTCCGGGGATCCGTCGAC | pKD13 R_MCA1082 DWN |
| oCAH1834 | acggatccccggaatGACGGAAGTCGGGTTTAG | MCA1082 DWN F_pKD13 |
| oCAH1835 | taaaacgacggccagtgccaagcttGTCCATCAGAACAAGCAG | MCA1082 DWN R_pK18 |
| **SmbP1-3xFLAG plasmid** | | |
| oCAH1824 | gtgatagagaaaagtgaaATGAACGTTCTGAACAGAGGCATCA | MCA1082 (smbP1) F_01 |
| oCAH1825 | GATGTCGTGGTCCTTGTAGTCACCGTCGTGGTCCTTGTAGTCGGGCGCGGCTTTCAAGTG | MCA1082 (smbP1) R_3xFlag |
| oCAH1826 | CAAGGACCACGACATCGACTACAAGGACGACGACGACAAGTAAGCTTGACCTGTGAAGTG | 3xFlag F_01 |
| oCAH3 | TTCACTTTTCTCTATCACTGATAG | pCAH01_rev |
| **SmbP2-3xFLAG plasmid** | | |
| oCAH1828 | gtgatagagaaaagtgaaATGAAAAACGACATGAACATTTTC | MCA2111 (*smbP2*) F_01 |
| oCAH1863 | GATGTCGTGGTCCTTGTAGTCACCGTCGTGGTCCTTGTAGTCCGGAGCCTTTTCCTTTTC | MCA2111 (*smbP2*) R_3xFlag |
| **RT-qPCR** | | |
| oCAH1870 | AAGGCAGAGGCGTTGAAA | *smbP1* RT F |
| oCAH1871 | GATCGCAGCGTCGTAGTG | *smbP1* RT R |
| oCAH1874 | GAAGACGCCGAGAAACATCT | *smbP2* RT F |
| oCAH1875 | TTTCTTCAGCTCCCGGAAAG | *smbP2* RT R |
| oCAH2229 | AAGACGGGCTATTACATGCTG | MCA2589 (*mopE*) RT F |
| oCAH2230 | GAGATCGTGATGTTGACCCAG | MCA2589 (*mopE*) RT R |
| oCAH2231 | TCGAAATCACCAAGGAGCC | MCA2130 (*pmoD*) RT F |
| oCAH2232 | TTCGTTCACCAGCGTCAC | MCA2130 (*pmoD*) RT R |
| oCAH2233 | GATATGGCCTGGTATGACGAG | MCA0421 RT F |
| oCAH2234 | GGAGATGGAATAGTTGGGAGC | MCA0421 RT R |
| oCAH2239 | CAACGACTTCCTGGCTCTG | MCA2170 (*copC*) RT F |

| | | |
|---|---|---|
| oCAH2240 | TGAAATCAAGTCTGGCGTCG | MCA2170 (*copC*) RT R |
| oCAH2243 | GATGTCCTTCGTACTCATGGG | MCA0705 (*copA*) RT F |
| oCAH2244 | CGTCAGTGGTTGCAGTTCC | MCA0705 (*copA*) RT R |
| oCAH2245 | CAGCATGACCGTGATTTTCG | MCA0019 (*copD*) RT F |
| oCAH2246 | TCCGAGCACCAGATTGATG | MCA0019 (*copD*) RT R |
| oCAH2247 | GGTATGTGTCTGGTAGCGATG | MCA0807 (*copD*) RT F |
| oCAH2248 | AAGAACAGGAAGATGCTCAGG | MCA0807 (*copD*) RT R |
| oCAH300 | TTCAAGGAACTGACCGATACG | Bath *rpoD* RT F |
| oCAH301 | GACTCTATGAACTCCGCCTTG | Bath *rpoD* RT R |

[a]Lowercase sequence are homology arms for isothermal assembly. Red text is 3xFLAG sequence.
